# Systematic Benchmarking of Sequencing-based Spatial Transcriptomics Workflows

**DOI:** 10.64898/2026.12.08.772123

**Authors:** Yang Xu, Yupei You, Yue You, Wenle Ren, Shihong Lu, Xiaodong Liu, Luyi Tian, Yunshun Chen, Matthew E. Ritchie

## Abstract

Spatially resolved transcriptomics has revolutionized the molecular profiling of intact tissues, yet accurate spatial domain identification remains a major analytical bottleneck. While numerous algorithms have emerged, previous benchmarking efforts typically evaluate pipeline components such as normalization, feature selection and clustering separately, using default parameters, which ignores the cumulative and interactive impacts of these methodological choices. Here, we present *SpaBench*, a comprehensive framework for sequencing-based spatial platforms (including 10X Visium, Visium HD, Slide-seq and Stereo-seq) that evaluates 400 analytical workflows using various metrics across 8 tissue types and 12 datasets with ground truth labeling. Based on 4,663 workflow results under default parameter settings, we observe that intrinsic sample characteristics have the largest effect on spatial annotation accuracy, followed by the choice of clustering algorithm, whereas the choice of normalization and feature selection methods has a minor effect on downstream results. Overall, we observe that workflows using stlearn and SpaGCN provide accurate outputs under default settings. Applying targeted hyperparameter optimization over 50,000 parameter trials, we show that results from 88.6% workflows can be improved across various tissues, with pipeline combinations involving SpatialPCA, SpatialLeiden and BANKSY showing the most substantial and consistent performance improvements. Supported by the interactive web application *SpaBench Explorer*, our findings provide researchers with practical guidelines for navigating technical trade-offs and optimizing workflow design in sequencing-based spatial transcriptomics analysis.

## Main

Spatially resolved transcriptomics (SRT) allows the measurement of gene expression patterns in a spatial context and is rapidly evolving to transform our ability to study biological systems at unprecedented resolution [1]. These technological advances have accelerated research across various fields, allowing the dynamic tumor microenvironment to be spatially profiled in Cancer Research [2], mapping spatiotemporal transcriptome dynamics in the developing mouse embryo in Developmental Biology [3], and refining drug screening precision by resolving pathway-specific drug responses within the spatial tissue context in Drug Discovery Research [4].

A wide range of computational tools are available to deal with the different analytical steps involved in SRT analysis, such as normalization, feature selection, dimensionality reduction, and clustering, many of which have been adopted directly from the single-cell analysis field, while others have been developed to specifically make use of the additional spatial-level information [5]. As there are multiple algorithms for each specific task, benchmarking is of critical importance, helping researchers to choose the optimal combination of methods into a pipeline that suits their research question. In single cell RNA-seq, workflow-level benchmarking was well established, allowing the contribution of each analytical step to be quantified [6], with recent work showing that broader parameter exploration improves performance clustering performance [7]. In sequencing-based spatial transcriptomics (sST), by contrast, previous benchmarking and methodological studies have focused on individual pipeline components on data from the 10X Visium platform [8, 9] which established important baselines but were limited in their technological and tissue breadth, leaving open questions about the generalisability of their conclusions to higher-resolution platforms such as Visium HD and Stereo-seq, and overlooked the cumulative impact of method choices on final results [10, 11]. More recently, a study that systematically compared over 20 clustering methods across 15 datasets spanning nine SRT technologies [12] found that performance differences arising from parameter configurations of the same method can exceed differences between distinct methods, underscoring that parameterisation is a critical and frequently neglected axis of evaluation.

To explore these issues more fully, we present SpaBench, a large-scale evaluation of 400 distinct sST workflows across a wide range of tissue types profiled across mainstream sequencing-based platforms, including 10X Visium and Visium HD, BGI Stereo-seq and Slide-seq. Our analysis assesses three main aspects: (i) workflow accuracy, which evaluates how closely different pipelines converge on known biological structures; (ii) hyperparameter fine-tuning, where we quantify the sensitivity of outputs to subtle shifts in algorithmic parameters, and (iii) tissue- and platform-specific performance to assess whether workflows perform consistently across tissues with different spatial patterns across different spatial technology platforms. This study provides a rigorous foundation for the systematic evaluation of sST workflows, offering a standardized framework that captures the critical interplay between normalization, feature selection, dimensionality reduction, and clustering across diverse biological architectures.

## Results

### SpaBench enables systematic benchmarking of sST workflows

To ensure that our benchmarking covered mainstream sST platforms and tissue contexts, we curated 12 publicly available datasets, 10 of which were accompanied by full ground truth (GT) labeling, either provided by expert pathologists or derived computationally with rigorous validation (Table 1). For the remaining datasets, which include Mouse embryo (Visium) and Mouse brain hippocampus (Visium, Visium HD) samples, we manually annotated the embryonic eye and the cornu ammonis (CA)1, CA2, CA3, and dentate gyrus (DG) subfields, respectively, using established markers and relatively well-defined morphological characteristics (Supplementary Fig. 1).

**Table 1:** Summary of the benchmarking datasets used in this study.

| **Dataset Name** | **Species** | **Tissue** | **Platform** | **Source** | **GT annotation** |
|---|---|---|---|---|---|
| SS_Mouse_OB | Mouse | Olfactory bulb | Slide-seqV2 | [15] | Manual |
| SS_Mouse_Hippo | Mouse | Brain Hippocampus | Slide-seqV2 | [16] | Manual |
| MOSTA | Mouse | Embryo | Stereo-seq | [3] | Computational |
| ST_Mouse_Liver | Mouse | Liver | Stereo-seq | [17] | Computational |
| ST_Mouse_Brain | Mouse | Brain | Stereo-seq | [18] | Computational |
| Visium_Mouse_EB | Mouse | Embryo | Visium | [19] | Manual |
| Visium_Mouse_Brain | Mouse | Brain | Visium | [20] | Computational |
| Visium_HCC | Human | Hepatocellular carcinoma | Visium | [21] | Manual |
| Visium_Breast_Cancer | Human | Breast | Visium | [22] | Manual |
| Visium_DLPFC | Human | Prefrontal Cortex | Visium | [23] | Manual |
| VisiumHD_Col_Cancer | Human | Colon | Visium HD | [24] | Manual |
| VisiumHD_Mouse_EB | Mouse | Embryo | Visium HD | [14] | Manual (ROI) |
| VisiumHD_Mouse_Brain | Mouse | Brain | Visium HD | [14] | Manual (ROI) |

To systematically benchmark the sST analysis landscape, we assembled end-to-end workflows by combining four normalization, eight feature selection, two dimensionality reduction, and ten clustering methods (Table 2). These algorithm combinations yield 400 unique workflows that we implemented in SpaBench (Fig. 1), a Snakemake-based framework that executes workflows, computes standardized performance metrics, and integrates an Optuna-based hyperparameter refinement module.

**Figure 1:**
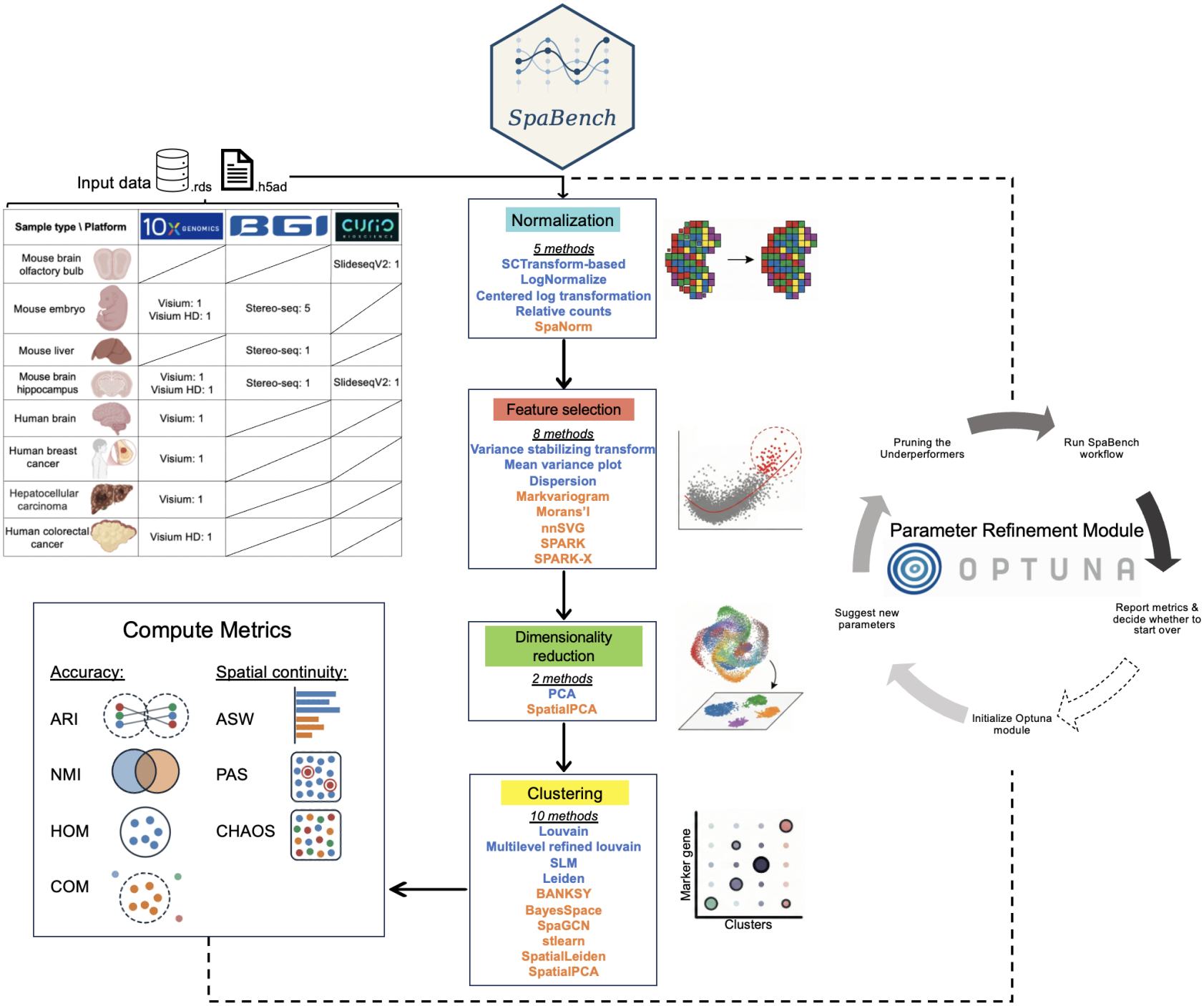
Overview of the SpaBench workflow and benchmarking study design. SpaBench is built upon the Snakemake workflow management system, ensuring computational reproducibility and seamless scalability across high-performance computing environments. The framework integrates four normalization, eight feature selection, two dimensionality reduction, and ten clustering algorithms into 400 unique sST workflows, followed by the computation of accuracy metrics (ARI, NMI, HOM, COM) and spatial-continuity metrics (ASW, PAS, CHAOS). Notably, implemented algorithms are balanced between non-spatial (i.e. methods that use transcriptomic data only) and spatially-aware ones (methods highlighted in blue and orange respectively). In addition, a hyperparameter optimization module powered by Optuna is implemented to allow SpaBench to navigate the parameter space autonomously. SpaBench supports input from four sST technologies, including 10X Visium (Standard and HD), BGI Stereo-seq, and Slide-seq. *SpatialPCA is a combined dimensionality-reduction and clustering method, and is enumerated only once across the two steps.

**Table 2:**
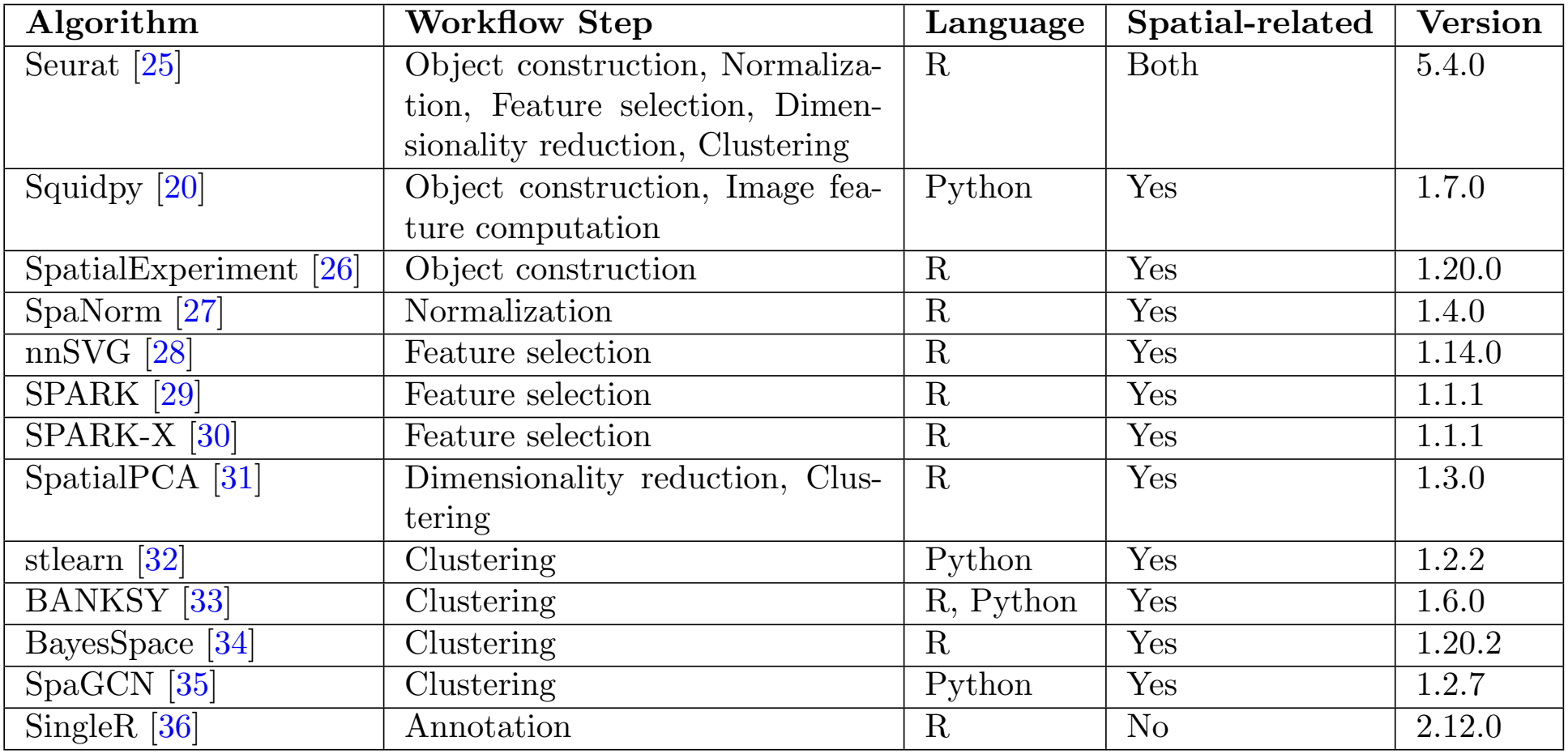
Summary of algorithms used in SpaBench.

We used the adjusted Rand index (ARI) as the primary evaluation metric for this study to compare results across datasets with heterogeneous cluster granularity and sizes. For samples with partial GT annotation restricted to selected regions of interest (ROIs, Supplementary Fig. 1), we instead evaluate workflow performance using the F1-score, which quantifies recovery of individual ROIs without penalizing predictions in the remaining unannotated regions. Other benchmarking metrics (Table 3), including NMI, HOM, COM, ASW, PAS, and CHAOS are also reported alongside for completeness.

**Table 3:**
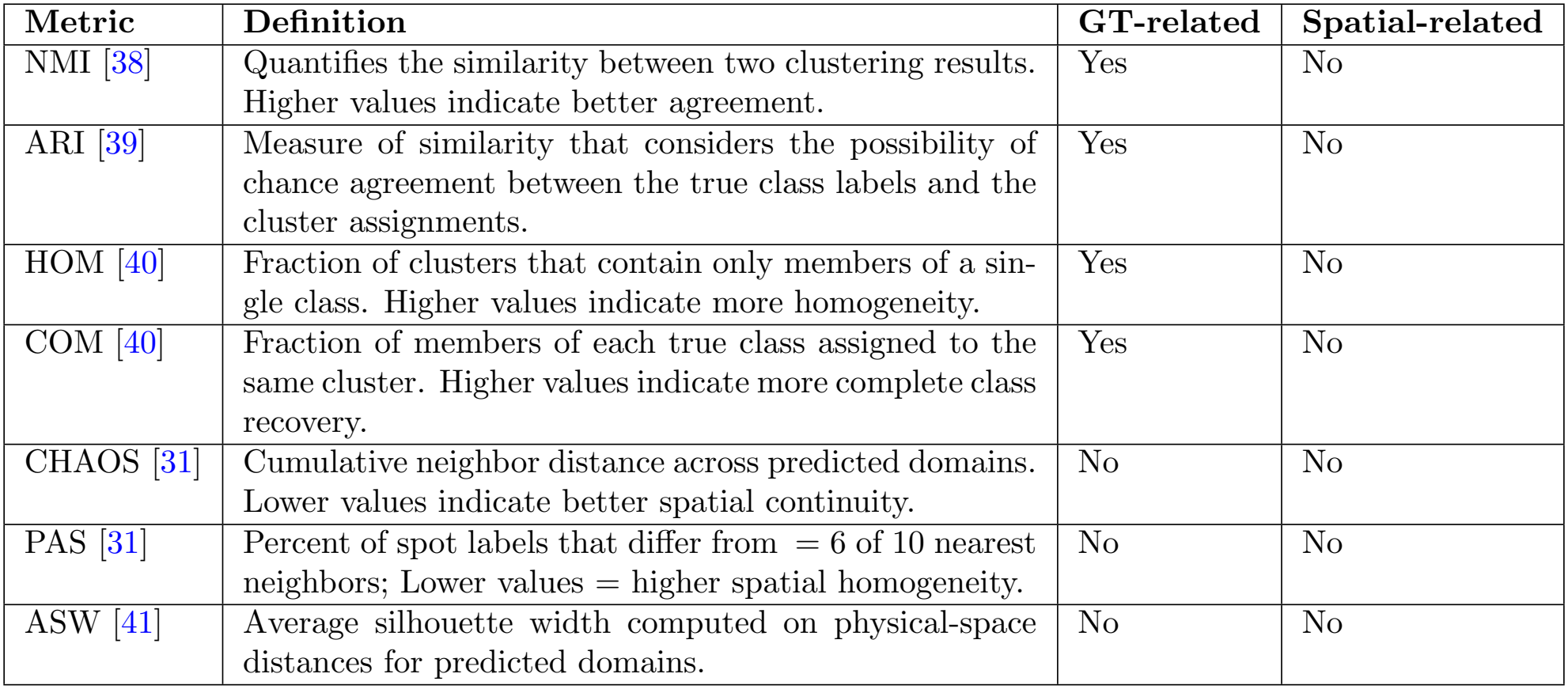
Summary of benchmarking metrics calculated in SpaBench.

### Clustering method has the greatest influence on workflow accuracy

We first evaluated workflow performance across tissues and platforms that had full GT labeling under the *default parameter settings* specified in each algorithm at each analytical step, with workflow coverage per sample summarized in Supplementary Fig. 2a. SpaGCN- and stlearn-based workflows consistently had the best performance in terms of average ARI, regardless of the upstream normalization and feature-selection choices (Fig 2a). In contrast, SpatialPCA-based workflows ranked lowest, with the exception of pairings with RC normalization and mvp feature selection (Fig. 2a). Most non-spatial clustering methods (Louvain, Louvain refine, and SLM) produced highly similar performance across different normalization and feature selection combinations. These findings suggest that clustering algorithm choice has the greatest impact on overall workflow ranking. Stratifying instead by feature-selection method revealed a complementary pattern: the spatially-aware feature-selection methods SPARK paired particularly well with spatially-aware clustering algorithm stlearn (paired Wilcoxon test, BH-adjusted p = 0.026) (Fig. 2a). In contrast, workflows stratified by normalization choice showed little systematic structure towards the overall accuracy. The single notable exception was the RC and mvp combination, where most clustering methods yielded substantially reduced ARI compared to other upstream combinations, while SpatialPCA performed strongly than usual. These results indicate that upstream choices in normalization and feature selection methods interact subtly with specific clustering algorithms. When the benchmark objective changed to samples with partial GT labels, workflows that involve non-spatial clustering methods often captured more accurate profiling of precise spatial regions than spatially-aware ones overall (Fig. 2b). Notably, stlearn showed strong platform dependence where it achieved near-perfect accuracy when paired with markvariogram, SPARK, and nnSVG on the mouse embryo Visium sample; however, its performance degraded and became highly variable when dealing with two Visium HD samples. SpaGCN demonstrated high consistency on the Visium sample, maintaining a stable average F1 score above 0.75 across nearly all (38 of 40) normalization and feature selection configurations (Supplementary Fig. 2b).

**Figure 2:**
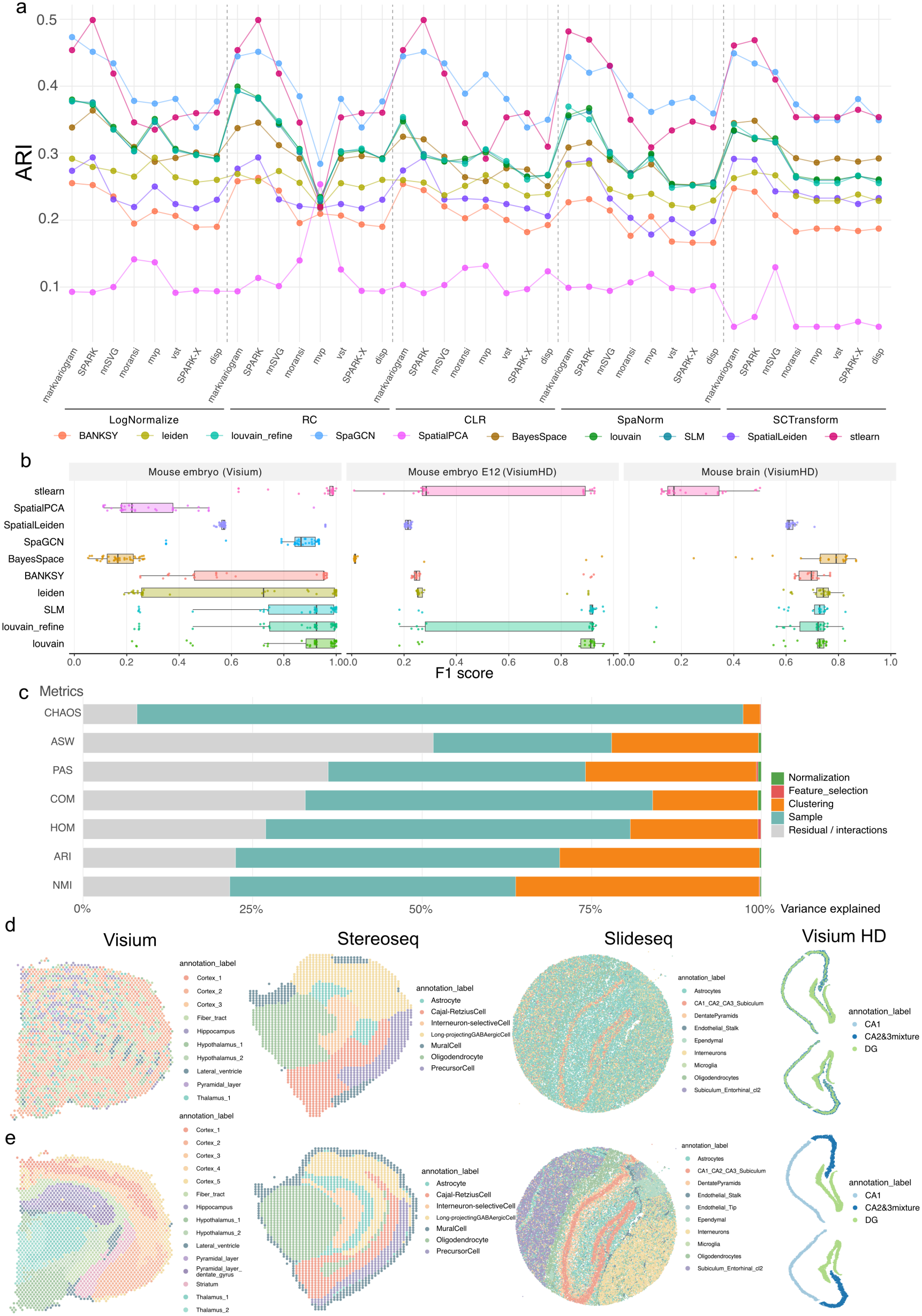
Workflow accuracy performance across samples under default parameters. **a.** Ranking plot showing average ARI over 14 samples based on 400 distinct sST workflows, coloured by clustering methods; x-axis labels denote normalization and feature selection combinations. **b.** Boxplot showing F1 score for three samples based on partial ground truth labeling across 400 and 200 distinct workflows for Visium and Visium HD samples, respectively. **c.** Stacked bars show the proportion of total variance in each metric attributable to normalization, feature selection, clustering, sample, and residual, estimated by variance-components analysis. **d.** Cross-platform cell type annotation of mouse brain sections for workflows with low ARI performance. **e.** Cross-platform cell type annotation of mouse brain sections for workflows with superior ARI performance.

To quantify the relative contribution of each pipeline step to overall variability in performance across a range of metrics (Table 3), we conducted a Variance Components Analysis (VCA). This analysis attributed the main source of variability in each metric to sample-to-sample variation (47.8% towards ARI), which highlights the biological and technical diversity of our carefully curated benchmarking datasets, followed by the choice of clustering algorithm, which accounted for around 30% of total variance in the ARI metric, with substantially smaller contributions from the normalization and feature selection steps (Fig. 2c). The residual variance for each metric captures interactions between pipeline steps and whether specific algorithm combinations across steps perform synergistically or antagonistically beyond the additive contribution of each step alone.

### High-performing workflows recover biologically coherent spatial architecture across platforms under default settings

The mean ARI across workflows indicated substantial room for improvement for the majority of samples. For illustration, we highlight four such workflows applied to the mouse brain hippocampus tissue type across 4 distinct platforms. In particular, workflows with low ARI performance (LogNormalize + vst + SpatialPCA for Visium, RC + mvp + Louvain for Stereo-seq, CLR + disp + BANKSY for Slide-seq and LogNormalize + mvp + BayesSpace for Visium HD) produced cell type annotations that appeared to be spatially scattered or aggregated into arbitrary, incoherent domains (Fig. 2d). In contrast, a subset of workflows already performed strongly using their default parameter settings: SpaNorm + nnSVG + stlearn for Visium, SCTransform + disp + SpaGCN for Stereo-seq, RC + moransi + BayesSpace for Slide-seq and LogNormalize + vst + SpatialLeiden for Visium HD. The cell type annotation results based on those workflow outputs recovered spatial architecture consistent with each platform’s resolution: organized cortical layers in the Visium sample, the distinct hippocampal region in the Slide-seq sample, individual hippocampal subfields (CA1–3 and DG) in the Visium HD sample and the clear separation of neuronal versus non-neuronal populations in the Stereo-seq sample (Fig. 2e).

### Hyperparameter optimization improves workflow accuracy

Prompted by our VCA results that identified clustering as a major determinant of workflow efficacy, we hypothesized that low accuracy workflow outputs stemmed from suboptimal default parameters and prioritized hyperparameter refinement of the clustering step in subsequent workflow refinement evaluations. Given the robust baseline performance of numerous workflows with default configurations, we strategically put our refinement efforts towards under-performing workflows in a sample-specific manner. To accomplish this, we used the Optuna optimization module (Fig. 1) to perform hyperparameter sweeps, comparing the new ARI obtained against that obtained under default settings as a measure of improvement. Based on the similar baseline performance across non-spatial clustering methods, we select Louvain as a representative algorithm from this class of methods. Overall, drawing on over 50,000 workflow evaluations under non-default settings, our results revealed widespread performance gains across the algorithmic landscape. The distribution of performance improvements (ΔARI) demonstrated that the majority (88.6%) of workflows benefited from parameter tuning (Fig. 3a), with those incorporating SpatialPCA, SpatialLeiden and BANKSY achieving the most substantial performance improvements. Pairwise ARI comparisons between baseline and optimized configurations (Fig. 3b) showed that targeted parameter tuning can substantially improve the poor performance observed with default settings. Workflows that initially failed to partition samples in a spatially meaningful way, such as SpatialPCA, which yielded baseline ARI scores near zero, returned amongst the highest ARI values following refinement. Although normalization and feature selection were not part of the refinement process, we observed that SCTransform paired stably with every clustering algorithm irrespective of the feature selection method (Supplementary Fig. 3). In addition, the pairwise Jaccard index showed that SPARK and SPARK-X, and nnSVG and SPARK produced relatively high overlap in their feature sets compared to other method pairs (Supplementary Fig. 4), however, this similarity in features (genes) did not lead to consistency in downstream clustering performance, where the corresponding workflow ARIs remained discordant.

**Figure 3:**
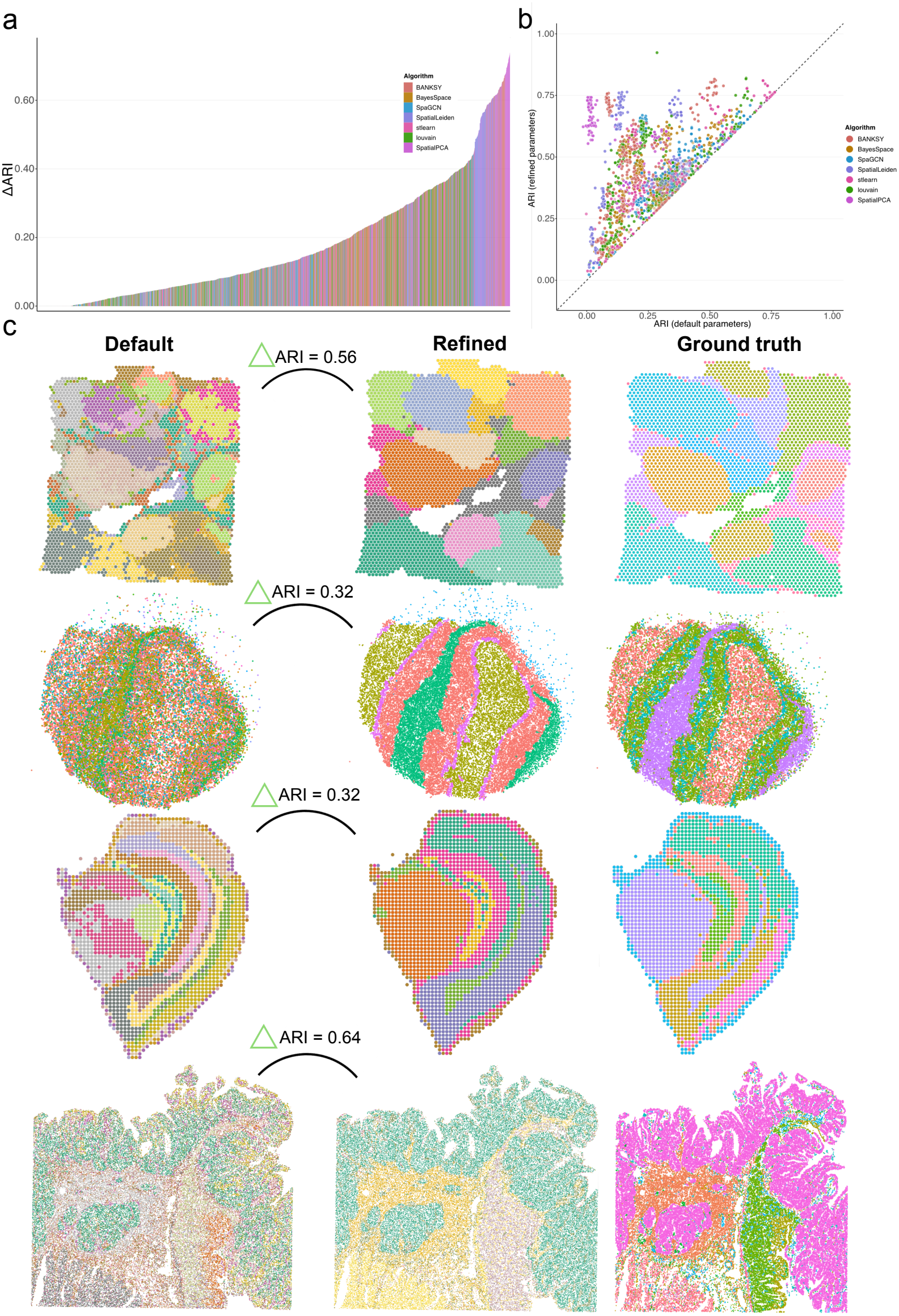
Parameter refinement improves workflow accuracy across algorithms, samples and platforms. **a.** Bar plot showing ΔARI (refined minus default ARI), coloured by clustering algorithm and ordered by increasing ΔARI. Each bar represents a distinct workflow; in total 2574 dataset x workflow refinement configurations, each compared to default settings. **b.** Scatter plot showing ARI under default settings (x-axis) versus refined parameters (y-axis) across different workflows and datasets. Each point represents one workflow, coloured by clustering algorithm with same details as in **a**. The dashed line marks *y* = *x* equality and the vertical offset from the diagonal equals the ΔARI plotted in **a**. **c.** Representative clustering results before (Default, left) and after (Refined, middle) parameter refinement for four datasets spanning four platforms, each shown as one end-to-end workflow: Human breast cancer (Visium - SpaNorm + nnSVG + SpatialLeiden); Mouse olfactory bulb (Slide-seq - CLR + mvp + BayesSpace); Mouse hippocampus (Stereo-seq – SCTransform + nnSVG + BayesSpace); Human colon cancer (Visium HD - SpaNorm + mvp + Louvain). The ground truth labels for each sample are shown on the right.

Beyond aggregate summary metrics, parameter refinement produced outputs that more accurately reflected the underlying tissue organization, as underperforming workflows frequently produced spatially scattered or arbitrary, tissue-incoherent outputs under default parameters (Fig. 3c, left) compared to the GT labels (Fig. 3c, right). Following parameter refinement, the same workflows successfully recovered the underlying anatomical GT across different tissue types and technologies (Fig. 3c, middle). Together, these findings underscore that the use of default parameters frequently leads to suboptimal results in sST analysis and that sample-specific hyperparameter optimization is an important step in recovering biologically meaningful spatial architecture. Our results also caution against a common practice of ranking workflows by a single global metric such as ARI when the biological question is about a specific region, cell population, or rare domain. Among the 30 workflows ranked highest by global ARI on the human breast cancer sample, most dropped in rank when re-ranked by region-specific F1 towards finer grained spatial region, with 26 of 30 dropping for DCIS/LCIS region (Supplementary Fig. 5).

### ΔPAS tracks workflow accuracy gains in the absence of ground truth labels

In practice, a persistent challenge is the absence of GT annotations for most sST datasets, a context in which investigators must evaluate the efficacy of hyperparameter refinement. We therefore explored whether a fully unsupervised signal, the percentage of abnormal spots (PAS) could serve as such an indicator. PAS is the fraction of spots whose cluster label differs from that of at least 6 of their 10 nearest neighbors, with lower values indicating a more spatially coherent clustering pattern. Specifically, we tested whether the change ΔPAS might track the change in ΔARI between parameter refinement and default parameter settings. Grouping samples by whether refinement produced a meaningful accuracy gain (ΔARI *>* 0.1 as “high improvability” versus ΔARI *<* 0.1 “ow improvability”, (Supplementary Fig. 6a), we observed that ΔPAS and ΔARI were related mainly in the high improvability group where tuning increased ARI, and PAS tended to be lower (Supplementary Fig. 6b,c,d). In a representative cortical sample, this coincided with domains closer to the annotated laminar structure (Supplementary Fig. 6e). In the low improvability sample group, this relationship was weak or inconsistent.

### Tissue complexity affects workflow performance and cross-sample generalization

To summarize workflow performance in our study, we calculated the mean ARI within each of the five clustering groups, stratified by whether spatial information was used, both under default parameters and after hyperparameter refinement (Fig. 4a). We used the spatial coherence score (SCS) to quantify the spatial organization of each sample, where higher values denote highly contiguous spatial domains, and lower values reflect scattered or fragmented spatial structures [13]. Consistent with our previous VCA results, the capacity for algorithmic improvement was heavily dependent on tissue-specific biological context and complexity. Workflows that achieved high ΔARI in structurally well-defined tissues (e.g. mouse brain) gained considerably less ΔARI in samples with weak spatial coherence (Mouse Hippocampus Slide-seq) or samples at early developmental stages (Mouse Embryo E9). The gradient in SCS across samples (Fig. 4a) tracked the overall achievable accuracy, suggesting that the intrinsic tissue structure imposes an upper bound on the accuracy of the workflow rather than the choice of method alone. We identified the single workflow attaining the highest ARI for each sample to characterize the performance ceiling (Fig. 4b). Best-case accuracy spanned a wide range, from 0.87 (Human Colon Cancer) to 0.16 (HCC), and the mouse embryo series covered a narrower band of intermediate values (0.43–0.62). No single workflow achieved the best result across all samples and the optimal configuration varied by tissue type. We further ranked workflows by ARI within each dataset to observe their sample-wise performance, retaining each sample’s top 30 workflow combinations, and counted how often they appeared across these lists (Supplementary Fig. 7-8). Under default parameters, the most frequently recurring workflow ranked among the top 30 workflows in 9 out of 14 samples, with an intersection of 75 workflows in at least 3 samples. After refinement, this cross-sample generalization decreased, with only 56 workflows ranking among the top 30 in at least 3 samples. This suggests that hyperparameter optimization tends to be sample-specific, with the best-performing parameter settings for one sample not necessarily transferring to others.

**Figure 4:**
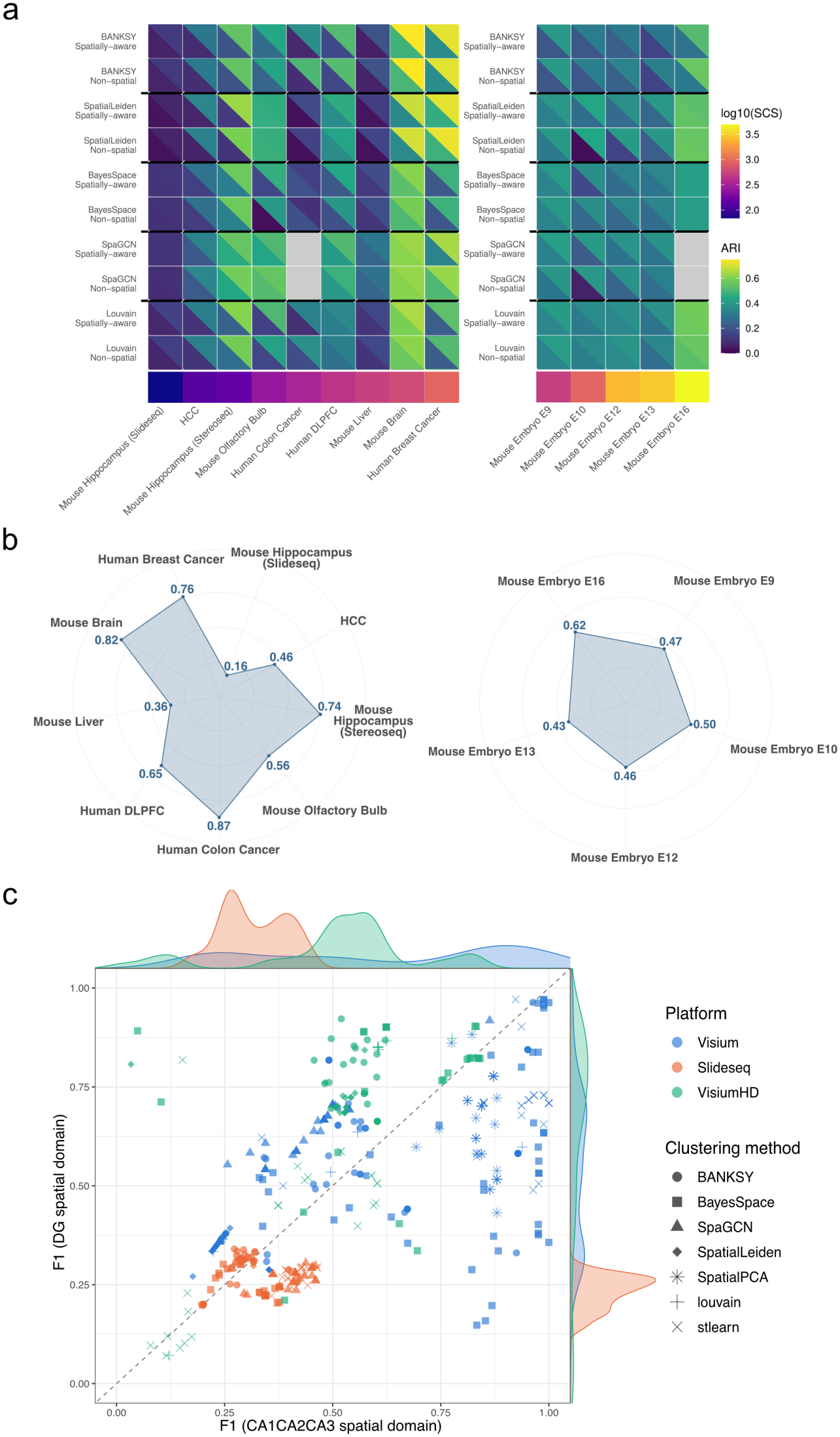
Parameter refinement consistently improves workflow accuracy across algorithms, samples and platforms. **a.** Bi-triangle heatmap plots showing the mean ARI before and after refinement across different workflow combinations per clustering group, samples are coloured by spatial coherence score (SCS) in log format, each cell splits into two parts: lower left part for mean ARI under default setting and higher right part for mean ARI after hyperparameter refinement. **b.** Radar plots showing the highest ARI one specific workflow can achieve for each sample. **c.** Per-workflow F1 score for the CA1-3 pyramidal layer versus the dentate gyrus (DG) across three mouse hippocampus samples under Visium, Slide-seq, and Visium HD, after parameter refinement. Each point represents one workflow, coloured by sample and shaped by clustering method. Marginal density curves along the top and right axes show the per-sample distribution of F1 (CA1-3) and F1 (DG), respectively. Per-sample Pearson *r* between the two F1 scores are reported: Mouse brain Visium (*r* = 0.6), Mouse hippocampus Slide-seq (*r* = 0.1), Mouse brain Visium HD (*r* =0.6).

### Spatial platform shapes domain-level workflow performance

We investigated the impact of platform on workflow performance using three mouse brain hippocampal samples profiled across different platforms (Fig. 4c). Comparing the F1 workflow scores for the CA1-3 subfields and the DG as two adjacent domains, we observed a strong platform dependence. The workflows reached high F1 scores on both domains on Visium and Visium HD with a strong positive correlation. For Slide-seq the scores were lower with negligible correlation, which is consistent with its sparse per-bin signal. The CA1–CA3 region emerged as the more readily resolved structure (median F1 = 0.81) while the DG region was more challenging (median F1 = 0.58) in the Visium sample. Visium HD had opposite results, with a median F1 of 0.56 for CA1-CA3 and 0.73 for DG respectively. The finer spatial bins used in the Visium HD analysis provide the spatial granularity required to map the dense, compactly organized DG granule cell layer. However, these bins fragment the structurally more diffuse CA1–CA3 pyramidal layer due to increased transcriptomic sparsity per spatial unit. The CA1–CA3 bins exhibited significantly lower transcriptomic depth than the DG bins (median 1,201 versus 1,468 UMIs and 939 versus 1,154 genes per bin; two-sided Wilcoxon rank-sum test, *P <* 1.1*^−^*^87^ and *P <* 5.1*^−^*^138^ respectively), a disparity that was absent at Visium’s spot-level resolution (*P* = 0.95 and *P* = 0.84 for the same comparisons), indicating that capture sparsity affects recovery of the CA pyramidal layer for the higher resolution Visium platform.

### Computational profiling and interactive exploration of benchmarking results

The required computational resource and runtime was tested across 400 workflows using the Mouse brain Visium sample. At default parameter settings, SpatialPCA required much higher peak memory and runtime than any other clustering methods (Fig. 5a). The same pattern held for the 280 workflows run at their refined, best-performing parameter settings (Fig. 5b). SpatialPCA-based workflows remained the most expensive while the computational cost of other clustering methods was broadly similar to that at default settings. In contrast, total workflow runtime was determined mainly by the feature selection method (Fig. 5c). Feature selection methods such as SPARK, nnSVG, or markvariogram each take more than 1 hour of runtime.

**Figure 5:**
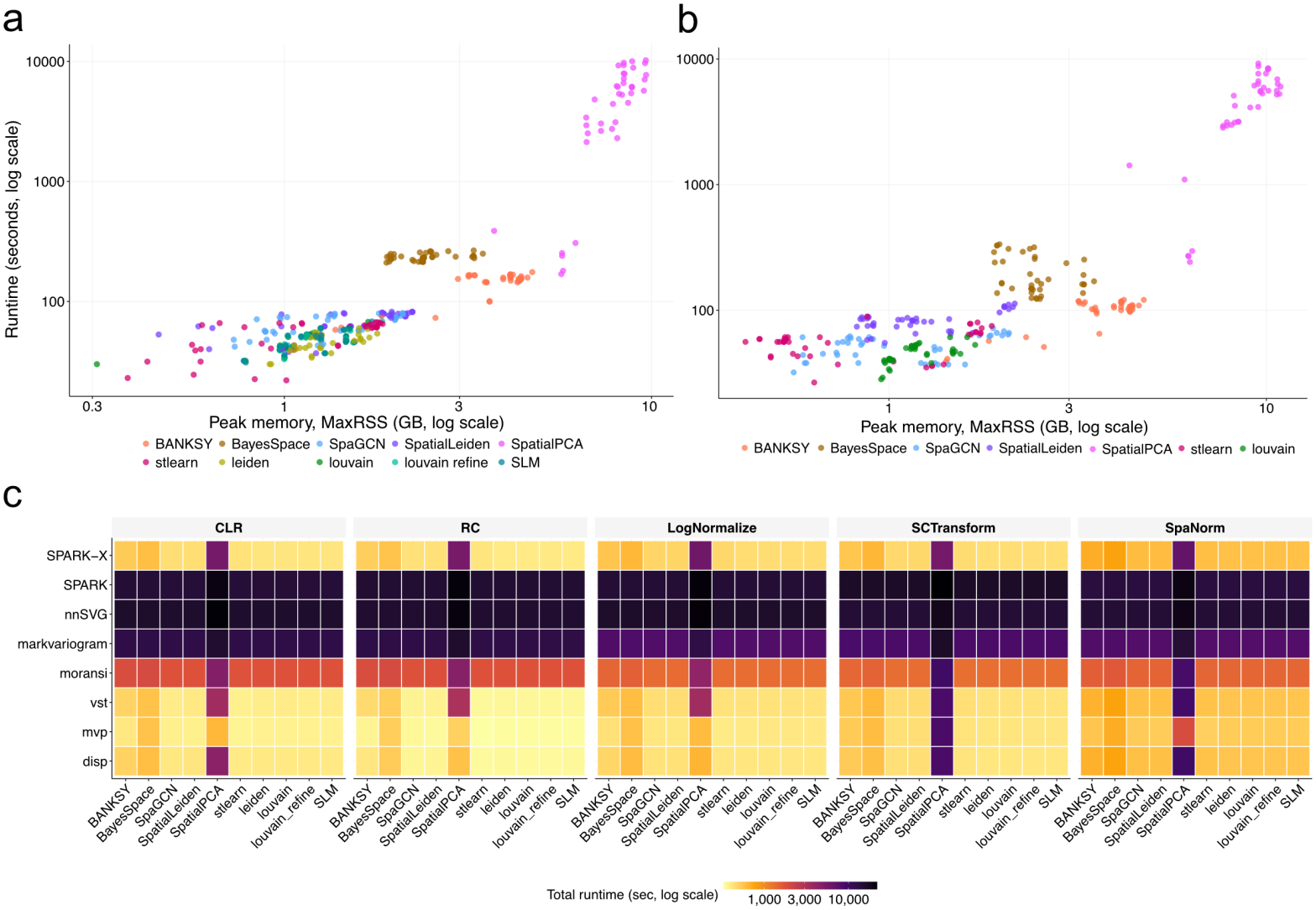
Computational resource consumed by distinct workflows on the 10X Visium Mouse brain sample. **a.** Scatter plot of peak memory versus runtime for the clustering step for 400 workflows under default parameter setting, colored by clustering algorithms. **b.** Scatter plot of peak memory versus runtime for the clustering step for 280 workflows after hyperparameter optimization, colored by clustering algorithms. **c.** Heatmap showing total runtime for 400 workflows, darker color corresponds to higher total runtime.

To make our benchmarking results easy to search, we developed SpaBench Explorer, a web-based companion application for interactive exploration (Supplementary Fig. 9). This web tool allows users to query workflow performance with custom filters, perform sample-level comparisons across workflows, and visualise workflow results against GT annotations. Integrated modules for variance-decomposition and hyperparameter-sensitivity allow researchers to quantify step-wise algorithmic interactions and tune pipeline design for specific tissues and platforms.

## Discussion

In this study, we introduce the SpaBench framework that performs systematic benchmarking of 400 end-to-end sST workflows using 17 curated samples with either expert manual annotation or computational labels that were verified using the literature.

Based on these results, we find that no single workflow performs the best uniformly across all sample types. Under default parameter settings, the workflows with the highest mean ARI across samples were only applicable to the Visium-profiled samples, while workflows with full sample coverage scored appreciably lower. We used VCA to partition each metric’s variance across sample, normalization, feature selection, and clustering method. Results showed that sample type and clustering method explained the two largest shares of variability, while normalization and feature selection explained relatively little variation. Guided by this finding, we performed workflow refinement that focused on the clustering step. Hyperparameter tuning helped improve the overall workflow accuracy for each sample. SpatialPCA- and BANKSY-based workflows gained the most from tuning, while SpaGCN- and stlearn-based workflows gained the least, as these methods were already top performers under default settings. Benchmarks run only at default settings inherited from single-cell analysis will underrate methods with stronger spatial components. Tuning helps improve performance by varying amounts across platforms and, more importantly, across samples regardless of where they start. When we compare each sample’s default performance against its best achievable performance, samples with almost the same baseline can have very different margins for improvement. Others are limited by the biological structure or platform noise can limit the results no matter how much parameter tuning is done. Some samples never surpassed a modest ARI ceiling under any workflow or parameter setting. These were tissues with continuous zonation or sparse, gradient-like structure such as mouse liver on Stereo-seq and mouse hippocampus on Slide-seq.

Further results concern the use of spatially-aware clustering methods. A common hypothesis is that spatially-aware methods should outperform non-spatial ones when the tissue domains are more spatially coherent. Using computed SCS based on the GT labels, we saw the opposite under default settings where the advantage of spatial methods got smaller as spatial coherence increased, and this effect disappeared once workflows were tuned. One reading of this is that on highly coherent tissue, even non-spatial clustering can find the right domains easily, and applying methods that add an extra spatial component to the analysis has little benefit. The advantage of spatial methods showed up in less coherent tissues after parameter fine-tuning, with suboptimal performance frequently observed under default settings. Additionally, computational cost is a related and under-reported constraint. For example, the spatial-graph construction implemented in SpatialPCA and SpaGCN scale with the square of the spot count, which makes them impractical at Visium HD resolution without changes to their low-level code under standard computer node limits. As sST platforms are moving toward single cell and sub-cellular resolution, these costs will decide methods’ practicality.

Based on the large scale parameter refinement trials, we further investigated whether the changes in ARI can be predicted using unsupervised, GT agnostic metrics. ΔPAS and ΔARI exhibited an inverse relationship, where higher ΔARI was associated with lower ΔPAS, especially for samples that saw substantial improvements in accuracy after tuning. A plausible reading of this is that only a large tuning-driven reorganization of domains is sufficient to register in an unsupervised coherence metric, whereas marginal changes in continuous or sparsely structured tissues can fall below what ΔPAS can resolve. We are cautious about over-interpreting this observation, as this relationship rests on thousands of parameter sweep runs per sample, whereas a typical analysis compares only a few workflows, for which ΔPAS would be far noisier and its behavior across the parameter space unobserved. It remains an open question for future work whether unsupervised spatial coherence signals can be developed into a reliable, GT-agnostic indicator of workflow improvement that can be broadly applied in analysis practice.

One of the limitations in the current study is the scalability of analytical frameworks. While implemented methods in SpaBench are computationally efficient when run on Visium samples, methods including SPARK, nnSVG, markvariogram, SpatialPCA and SpaGCN struggle at dealing with data that is subcellular or has high-spatial sparsity, such as that generated by Slide-seq and Visium HD technologies. This lack of scalability precludes the application of such methods to the analysis of large-scale, multi-sample cohorts which is an essential requirement for clinical studies and the construction of comprehensive spatial atlases. Another limitation is the lack of cell type annotation that can be used as GT labels for benchmarking purposes. While annotation resources from platforms with lower spatial resolution such as Visium are more achievable via bioinformatic analysis based on cell-specific markers and annotation suggestions provided by experienced pathologists, sub-cellular or high-density bin-based platforms like Visium HD face the challenge of generating unambiguous cell type annotations suitable for use in benchmarking studies.

In terms of future directions, expanding the collection of reference datasets across more tissue types and samples per tissue is a logical next step. A larger tissue panel would also allow for a more comprehensive test of whether workflow tunability can be predicted without GT labels. Evaluation could also move beyond ARI, which penalizes tissues with continuous and fine-grained spatial patterns, towards metrics suited to gradient structure used alongside region-specific accuracy. Looking further ahead, integrating agentic AI into the benchmarking framework could automate workflow selection and parameter tuning, streamlining the expansion of this study to new tissues and emerging spatial technologies.

Taken together, our study provides concrete suggestions for choosing suitable sST workflows for different tissue types. When selecting analytical workflows for new datasets, efforts are best spent on the choice of clustering algorithm rather than on normalization or feature selection. Where feasible, sample-specific hyperparameter tuning is a valuable investment, leading to improved performance over the default settings. To put these recommendations into practice, we provide SpaBench as a standardized framework for sST analysis that can be expanded to incorporate emerging methods and new technologies as the field evolves, together with SpaBench Explorer for interactive use of our benchmarking results.

## Methods

### Dataset Summary

In total, 12 datasets were curated in this study across four distinct sequencing platforms and eight diverse tissue types. Each dataset was selected based on the availability of high-confidence GT labels which refers to the identified cell types captured with specific spatial locations via expert manual annotation on a global scale (e.g. Human DLPFC dataset), via the expression of selected marker genes on a ROI scale (e.g. Visium HD Mouse embryo sample) or in a computational way (e.g. BGI MOSTA dataset). Table 1 summarizes the curated datasets in terms of sample species, tissue type, spatial platform, data source information and GT annotation method. Two in-house samples, including the Visium HD Mouse Embryo and Visium HD Mouse Brain were derived from the same reference materials established in the cadasSTre study [14] and are available at genographix.com. Detailed protocols for sample preparation, library quality control, and sequencing parameters for these samples are provided in the following sections.

### Sample generation

The experimental animals were group-housed under a 12h light–dark cycle and allowed to acclimate to the housing environment for 2 weeks after arrival. All of the procedures involving animals in this study were conducted in compliance with the ethical regulations for animal research and approved by the Animal Care and Use Committee of Westlake University (license number AP#23-111-LXD). For mouse brain tissue collection, 8-week-old male mice were deeply anesthetized with carbon dioxide, followed by rapid decapitation. The whole brain was rapidly dissected, excess surface liquid was carefully blotted away, and the tissue was placed into an embedding cassette filled with ice-cold Tissue-Tek Optimal Cutting Temperature (OCT) compound (Sakura, cat. no. 4583). The anatomical orientation of the brain was clearly marked, and then the tissue was immediately transferred to a -80 °C freezer for long-term storage. For mouse embryo collection, pregnant female mice at E12.5 were euthanized by deep carbon dioxide anesthesia. The entire uterus was rapidly excised and rinsed in ice-cold DPBS, then the uterus was separated under a stereo microscope and individual embryos were carefully dissected out. Excess surface liquid was gently blotted away, and the embryos were transferred into an embedding cassette filled with ice-cold Tissue-Tek OCT. The embryos were positioned in the sagittal position with forceps, their anatomical orientation was marked, and then the tissues were transferred to a -80 °C freezer for storage. Prior to performing the 10X Genomics Visium HD CytAssist Spatial Gene Expression Assay, the tissue blocks were removed from the -80 °C freezer. They were placed in a cryostat (Leica, cat. no. CM1950) set at -20 °C to equilibrate for at least 30 minutes. After equilibration, coronal sectioning was performed on brain tissues and sagittal sectioning on embryonic tissues. Cryosections were cut at a thickness of 10µm. Subsequent procedures were performed in accordance with the official experimental manual of the assay.

### Library QC and Sequencing

Prior to sequencing, the quality and integrity of the constructed libraries were assessed using an Agilent 4200 Bioanalyzer (Agilent Technologies), and the fragment size distribution conformed to the assay specifications of the 10X Genomics Visium HD CytAssist (with an average target insert size of 240 bp). Library sequencing was performed on the Illumina NovaSeq 6000 platform at Sequanta Technologies in Shanghai, China, with 2×150 bp paired-end sequencing. The sequencing depth was set to 25,000 read pairs per spot, in accordance with the manufacturer’s recommended specifications.

### Region of interest selection and annotation

We used the 8 µm binned data for the analyses of Visium HD samples. Embryo eye and hippocampus regions were selected from the Visium HD Mouse Embryo and Mouse brain respectively using Loupe Browser v9.0. To facilitate precise anatomical segmentation of the mouse embryonic eye, we used the spatial expression profiles of Pmel and Crybb3 as diagnostic landmarks. Pmel exhibits highly localized expression within melanocytes, delineating the peri-lenticular boundary in a characteristic circumferential pattern. This is complemented by the concentrated transcript density of Crybb3 within the lens and surrounding ocular tissues. These distinct spatial signatures enabled robust and reproducible selection of the ocular ROI. To segment the mouse hippocampal region, we carefully integrated morphological features with well established marker genes: Wfs1 and Fibcd1 for the CA1 sub-region, Pcp4, Grik4, and Cdh25 for the CA2 and CA3 sub-regions, and Prox1 for the dentate gyrus (DG).

### Quality control of spatial data

Publicly available spatially resolved gene expression data with corresponding ground truth annotations were retrieved from their original sources. We removed mitochondrial genes for all datasets and removed spatial spots/bins outside the captured tissue for datasets profiled with Visium/Visium HD. Before integration into the SpaBench framework, all datasets were converted to standardized RDS and H5AD formats.

### Algorithm Summary

#### SpaBench framework and data structures

A summary of the algorithms combined into pipelines that include normalization, feature selection and clustering steps is provided in Table 2. To allow comparisons between R- and Python-based workflows, SpaBench uses three main data structures. Seurat (v5, “Assay5”) objects are the primary format for the R-based steps. For algorithms based in Bioconductor (BayesSpace, SpaNorm), the Seurat object is converted to a SingleCellExperiment/SpatialExperiment object which contains counts, spatial coordinates, and image metadata. For the Python-based algorithms (SpaGCN, SpatialLeiden, stLearn), the raw counts are exported to AnnData (.h5ad) objects. Here, “squidpy” and “scanpy” are used for spatial-neighbour graph construction, preprocessing, and embedding. The cluster assignments are then imported back into Seurat to ensure all downstream steps use the same object type. Note that SpatialPCA combines dimensionality reduction and clustering into a single step and is therefore enumerated once, yielding 400 rather than 640 combinations.

#### Computational resource management

All SpaBench analyses were orchestrated with Snakemake (v9.8.0) for workflow management and SLURM (v25.11.5) for workload management on the high-performance computing cluster at the Walter and Eliza Hall of Institute of Medical Research. Each Snakemake run was submitted as a SLURM batch job with 24 to 64 CPU threads and 200 GB to 900 GB of RAM, depending on sample size, and a maximum wall-clock time of 48 hours. Workflows that exceeded the time limit or ran out of memory were recorded as failures for that sample. Wall-clock runtime and peak memory usage were recorded from the SLURM accounting records.

#### Normalization

Count matrices were normalized using five different methods before feature selection, creating separate branches in the pipeline. LogNormalize, CLR (centered log-ratio), SCTransform, and RC (relative counts) normalization were performed using Seurat. SpaNorm was run using the SpaNorm Bioconductor package on a SpatialExperiment object. Spatial locations with zero total counts (and, for Visium HD, fewer than 10 expressed features) were removed.

#### Feature selection

Feature selection was applied to normalized count matrices. Non-spatial methods and two spatially-aware available in Seurat, including “vst”, “dispersion” (“disp”), and “mean.var.plot” (“mvp”) and Moran’s *I* (“moransi”) and mark-variogram (“markvariogram”) were applied. nnSVG was run using the nnSVG Bioconductor package on the SpatialExperiment object. SPARK and SPARK-X were run via the SPARK package, with SPARK using its full spatial generalized linear mixed-model test and SPARK-X using its non-parametric test.

#### Dimensionality reduction

PCA was run using Seurat with UMAP embeddings computed for visualization. SpatialPCA was run using the SpatialPCA R package on Seurat objects containing raw counts and spatial coordinates.

#### Non-spatial clustering methods

Non-spatial clustering methods which include Louvain, SLM (Smart Local Moving), Leiden, and Louvain refine were run using the Seurat package.

#### BANKSY

BANKSY was run using the Banksy/SeuratWrappers R implementation directly on the Seurat object, using the selected variable features. The BANKSY embedding was then clustered. An optional spatial label-smoothing step (majority vote among each spot’s *k* nearest spatial neighbours via FNN) was also available.

#### BayesSpace

BayesSpace was run on a SingleCellExperiment created from the Seurat object, with spatial array coordinates added to colData. Clustering was performed used the top *d* principal components, a target number of clusters *q*, a spatial smoothing strength gamma, and a t- or normal-distributed emission model. The model was fitted by MCMC (nrep MCMC iterations, with burn-in iterations and mclust- or k-means-based initialization).

#### SpaGCN

SpaGCN clustering was run in Python on the AnnData object using the SpaGCN package. A spot-adjacency matrix was calculated from spatial coordinates, optionally weighted by histology-image similarity if an image was provided. The length scale *l* was tuned, and a resolution search was used to reach the target number of domains. The model was then trained for epochs and clustering was performed.

#### SpatialPCA

SpatialPCA was run using the SpatialPCA R package on the Seurat object raw counts and spatial coordinates. A SpatialPCA object was created with a custom gene list matching the selected variable features, and a Gaussian kernel with Silverman–Jones bandwidth selection was built over the coordinates. Spatially regularized principal components were estimated in either an exact or approximate mode. Final labels were generated by walktrap clustering on the spatial PC embedding, with *k*-nearest-neighbours, optionally followed by neighbourhood refinement.

#### SpatialLeiden

SpatialLeiden was run in Python on the AnnData object using the spatialleiden and squidpy packages. A latent neighbour graph was built with a spatial neighbour graph built from spot coordinates, then converted to a connectivity graph. Both graphs were used for clustering, weighting the spatial layer relative to the latent layer by a layer ratio parameter (default 1.8). If a target number of domains was specified, resolutions for both graphs were tuned before running the final clustering.

#### stlearn

stLearn clustering was run in Python on the AnnData object. If histology informed smoothing was used, the SME normalization function was run before scaling and PCA. A shared nearest neighbour graph was built and clustered with scanpy’s Louvain implementation or *k*-means.

### Hyperparameter optimization

Algorithms applied in the sST field often include hyperparameters that can be adjusted to help users refine the analysis results. However, manually testing each hyperparameter is a time-consuming and inefficient process. To improve algorithm performance in an efficient way and maintain high modularity at the same time, Optuna [37] was used within the SpaBench framework to search for optimal hyperparameter combinations via a Bayesian approach that supports easy parallelization across multiple nodes. Optuna is much faster than grid searching and more efficient than random searching by automatically pruning unpromising trials that perform poorly in the early stages. An Optuna study was created per (sample, algorithm) pair with the objective set to specific metrics using Optuna’s default tree-structured Parzen estimator sampler which models the conditional probability of good- vs. bad-performing parameter region from prior trials and proposes new candidates accordingly. Across all trials for a given run, the sampled parameters, resulting metrics and a success flag were accumulated into a results table and saved. Detailed optimized parameter information can be found in the Supplementary Table (Table 4).

**Table 4:**
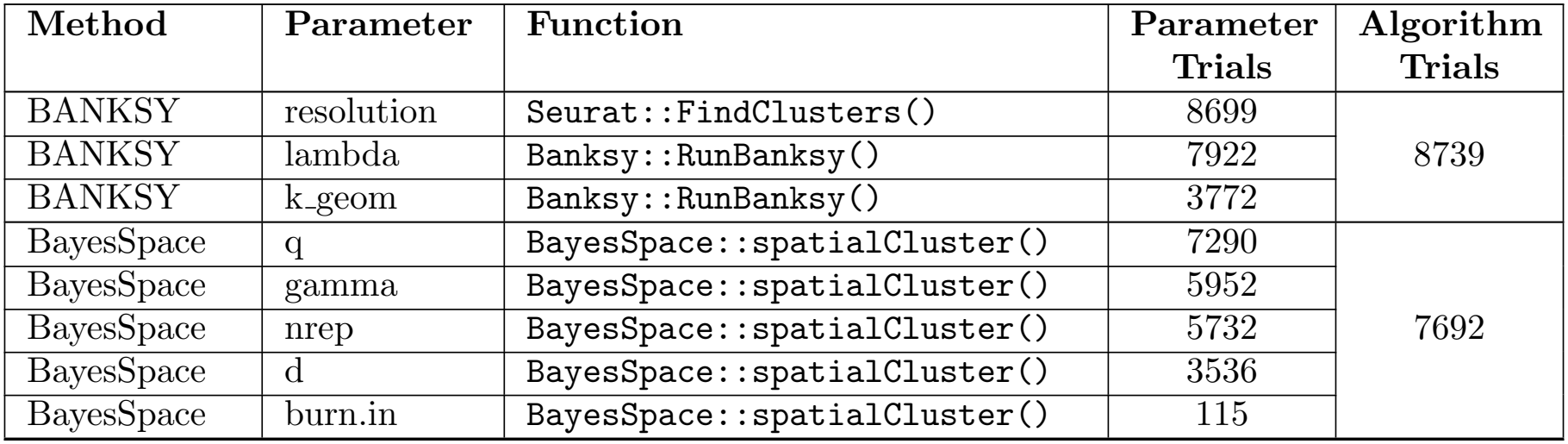
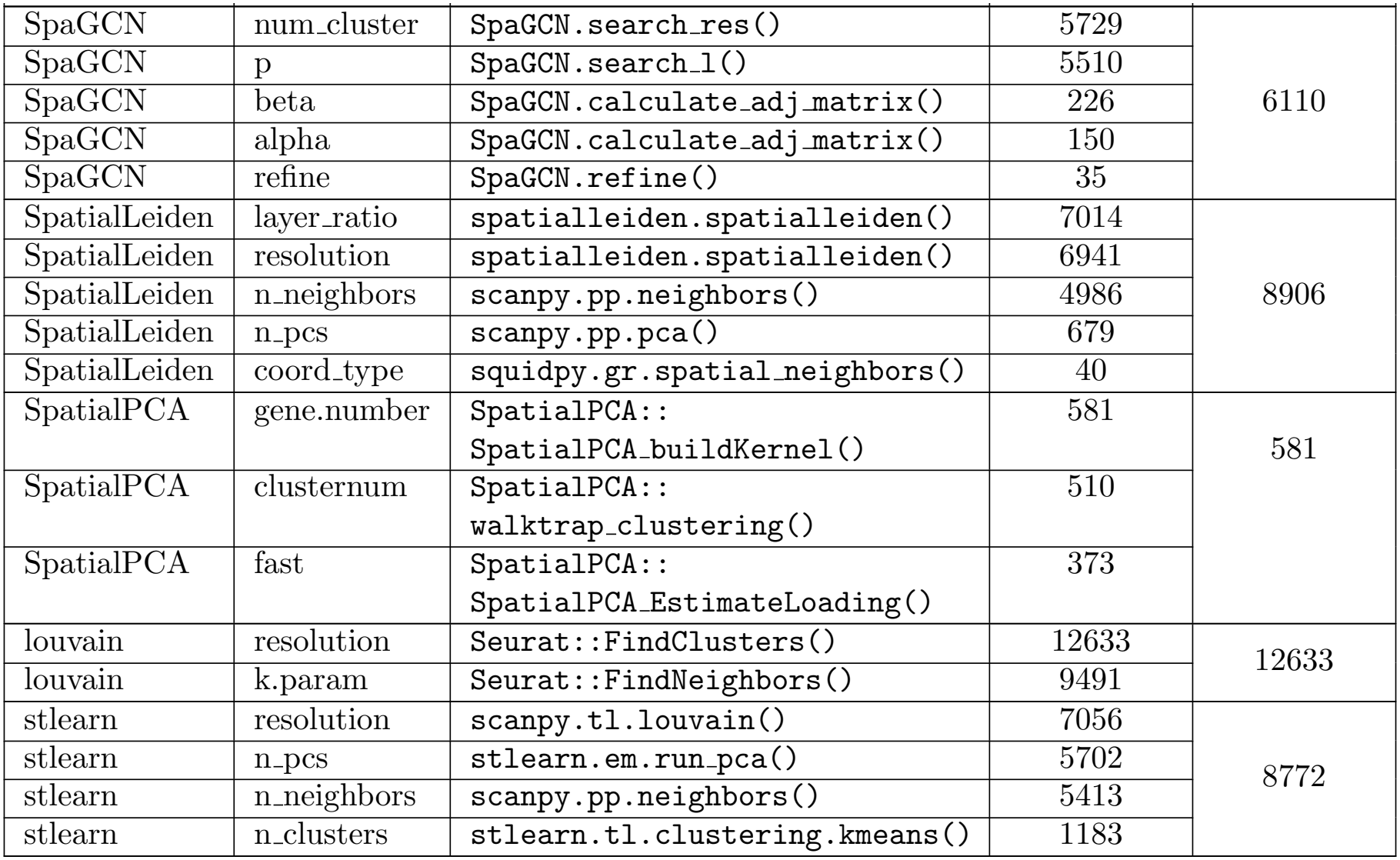
Clustering hyperparameters swept during parameter refinement.

| **Method** | **Parameter** | **Function** | **Parameter Trials** | **Algorithm Trials** |
|---|---|---|---|---|
| BANKSY | resolution | Seurat::FindClusters() | 8699 | 8739 |
| BANKSY | lambda | Banksy::RunBanksy() | 7922 |  |
| BANKSY | k_geom | Banksy::RunBanksy() | 3772 |  |
| BayesSpace | q | BayesSpace::spatialCluster() | 7290 | 7692 |
| BayesSpace | gamma | BayesSpace::spatialCluster() | 5952 |  |
| BayesSpace | nrep | BayesSpace::spatialCluster() | 5732 |  |
| BayesSpace | d | BayesSpace::spatialCluster() | 3536 |  |
| BayesSpace | burn.in | BayesSpace::spatialCluster() | 115 |  |
| SpaGCN | num_cluster | SpaGCN.search_res() | 5729 | 6110 |
| SpaGCN | p | SpaGCN.search_l() | 5510 |  |
| SpaGCN | beta | SpaGCN.calculate_adj_matrix() | 226 |  |
| SpaGCN | alpha | SpaGCN.calculate_adj_matrix() | 150 |  |
| SpaGCN | refine | SpaGCN.refine() | 35 |  |
| SpatialLeiden | layer_ratio | spatialleiden.spatialleiden() | 7014 | 8906 |
| SpatialLeiden | resolution | spatialleiden.spatialleiden() | 6941 |  |
| SpatialLeiden | n_neighbors | scanpy.pp.neighbors() | 4986 |  |
| SpatialLeiden | n_pcs | scanpy.pp.pca() | 679 |  |
| SpatialLeiden | coord_type | squidpy.gr.spatial_neighbors() | 40 |  |
| SpatialPCA | gene.number | SpatialPCA::SpatialPCA_buildKernel() | 581 | 581 |
| SpatialPCA | clusternum | SpatialPCA::walktrap_clustering() | 510 |  |
| SpatialPCA | fast | SpatialPCA::SpatialPCA_EstimateLoading() | 373 |  |
| louvain | resolution | Seurat::FindClusters() | 12633 | 12633 |
| louvain | k.param | Seurat::FindNeighbors() | 9491 |  |
| stlearn | resolution | scanpy.tl.louvain() | 7056 | 8772 |
| stlearn | n_pcs | stlearn.em.run_pca() | 5702 |  |
| stlearn | n_neighbors | scanpy.pp.neighbors() | 5413 |  |
| stlearn | n_clusters | stlearn.tl.clustering.kmeans() | 1183 |  |

#### Variance components analysis (VCA)

We fit a random-effects linear mixed model to quantify how much of each metric’s (Table 3) variability is attributable to individual pipeline stages versus the biological sample itself. For each metric independently, we specified four crossed random intercepts: Normalization, Feature selection, Clustering algorithms, and Sample type. Models were fitted using restricted maximum likelihood. Prior to modeling, we globally min-max-rescaled all metrics to a [0,1] range across the entire pooled dataset followed by logit transformation. This rescaling was computed globally rather than per-sample to preserve the inherent between-sample variance structure. Finally, the variance attributable to each random-effect grouping factor was extracted and expressed as a proportion of the total estimated variance.

#### SpaBench Explorer

The SpaBench Explorer is an application built upon R Shiny that allows users to systematically filter and rank both default and Optuna-tuned workflows across diverse clustering metrics and pipeline configurations. Users can visually inspect side-by-side per-spot spatial alignments between ground truth annotations and cluster assignments. A variance decomposition analysis framework was integrated to systematically partition performance variability across normalization, feature selection, and clustering stages. For users investigating hyperparameter optimization, the application also visualizes the Optuna sweep trajectories and parameter-response relationships.

## Metric Summary

To access workflow performance, SpaBench implements seven metrics spanning GT-based and unsupervised spatial measures, as detailed in Table 3.

## Data availability

All curated input data are deposited at https://doi.org/10.5281/zenodo.24242003.

## Code availability

The SpaBench workflow and scripts used for analysis are available via GitHub at https://github.com/mritchielab/SpaBench. The interactive companion web application, SpaBench Explorer is available at https://yangxuboom.shinyapps.io/SpaBench-explorer/.

## Disclosure of use of AI-assisted tools including generative AI

Claude Code was used to facilitate the writing and debugging of analysis scripts. All study design and interpretation of the results were made by the authors. The authors take full responsibility for the content and material of this manuscript.

## Acknowledgments

We thank the Research Computing team at WEHI for providing the computing resources, and Y. Cao for providing data preprocessing support for the Visium HD platform.

## Author information

### Contributions

Y.X. implemented the benchmarking framework, performed data analysis, generated figures and wrote the manuscript. Y.Y. and Y.Y. contributed to data analysis. W.R., S.L. and X.L. collected tissue and performed experiments on mouse hippocampus and mouse embryo using the Visium HD platform. L.T., Y.C, and M.E.R. designed the study, supervised data generation, analysis and interpretation and wrote the manuscript. All authors read and approved the final manuscript.

