## Supplementary Files for "Systematic Benchmarking of Sequencing-based Spatial Transcriptomics Workflows"

### Supplementary Figures and Information from “Systematic Benchmarking of Sequencing-based Spatial transcriptomics workflows”

#### Supplementary Figures

#### List of Figures



| | | |
|---|---|---|
| 1 | Manual annotation of 10X Visium HD Mouse brain and Mouse embryo samples | 2 |
| 2 | Workflow ranking of F1 score under default parameter setting and its coverage on samples | 3 |
| 3 | Workflow accuracy performance across samples after hyperparameter optimization | 4 |
| 4 | Concordance in feature selection results with different normalization combinations | 5 |
| 5 | Spatial-domain detection performance of the top 30 ARI-ranked workflows | 6 |
| 6 | $\Delta$PAS as a promising Ground truth label-free indicator for the improvement of workflow accuracy | 7 |
| 7 | Workflow recurrence across samples’ top 30 under default parameter setting | 8 |
| 8 | Workflow recurrence across samples’ top 30 after hyperparameter optimization | 9 |
| 9 | Overview of the SpaBench-Explorer Interface | 10 |

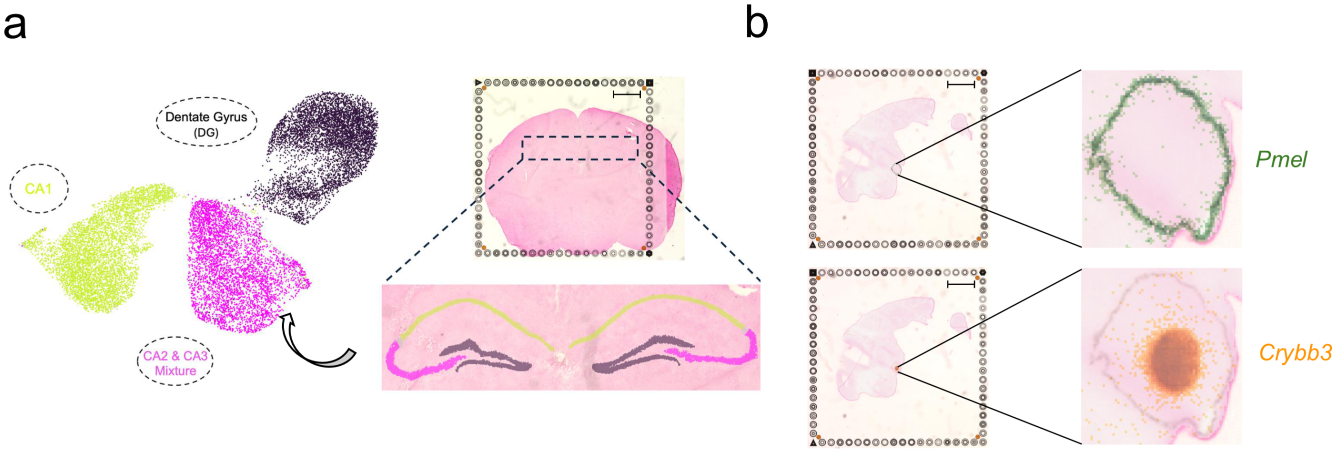


**Supplementary Fig.** 1: **Manual annotation of 10X Visium HD Mouse brain and Mouse embryo samples a.** Clustering result of the hippocampus region of the Mouse brain sample present three main subregions which includes CA1, CA2 and CA3 mixture, and the Dentate Gyrus (DG), corresponding to distinct anatomical references in the H&E image. **b.** The spatial gene expression pattern of two marker genes - Pmel and Crybb3, clearly encircles the mouse embryo eye lens and forms a circular pattern respectively.

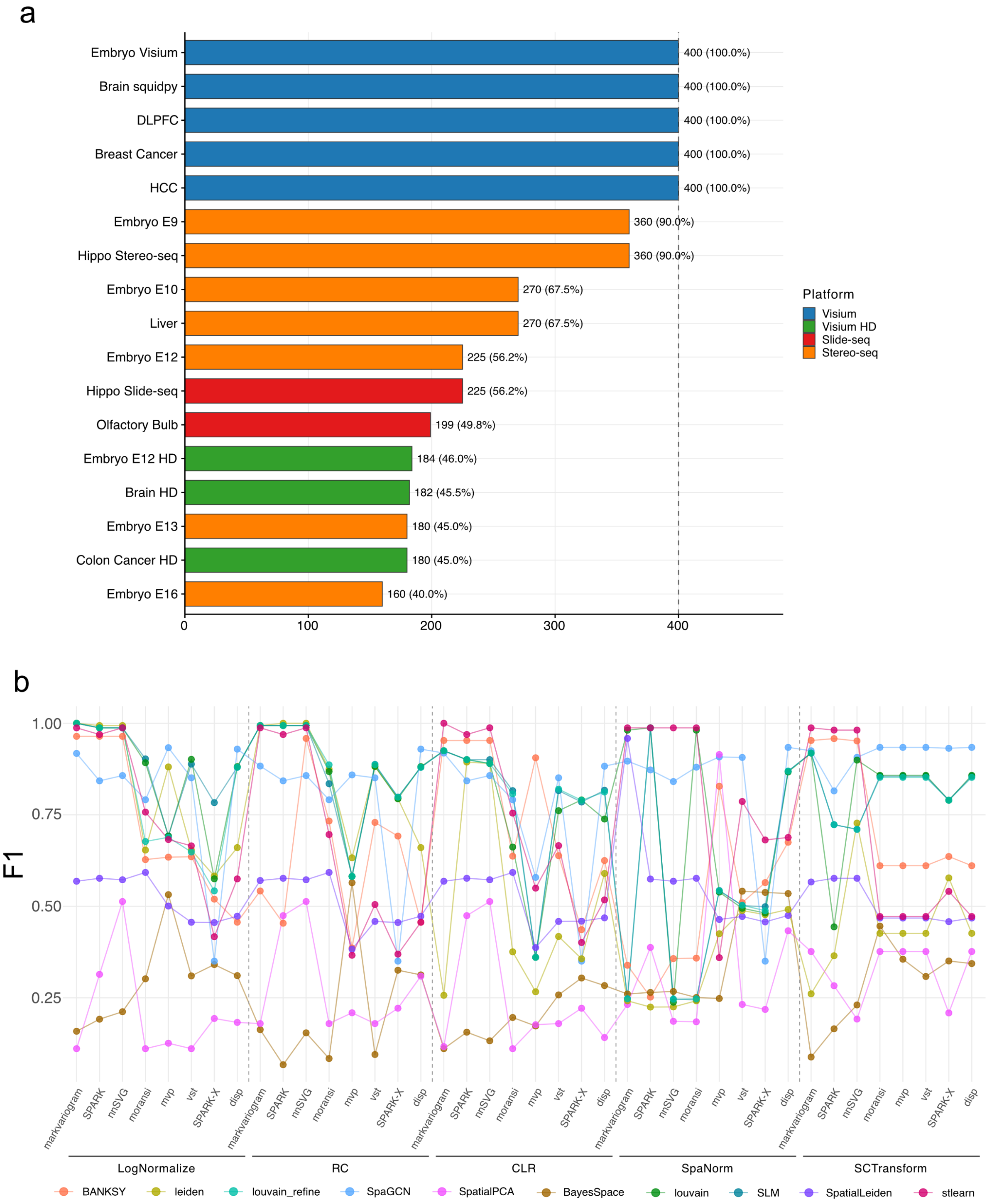



**Supplementary Fig.** 2: **Workflow ranking of F1 score under default parameter setting and its coverage on samples a.** Barplot showing workflow coverage on samples in this study, colored by platforms. **b.** Ranking plot showing average F1 over 3 samples based on 400 distinct sST workflows, colored by clustering methods; x-axis labels denote normalization and feature selection combinations.

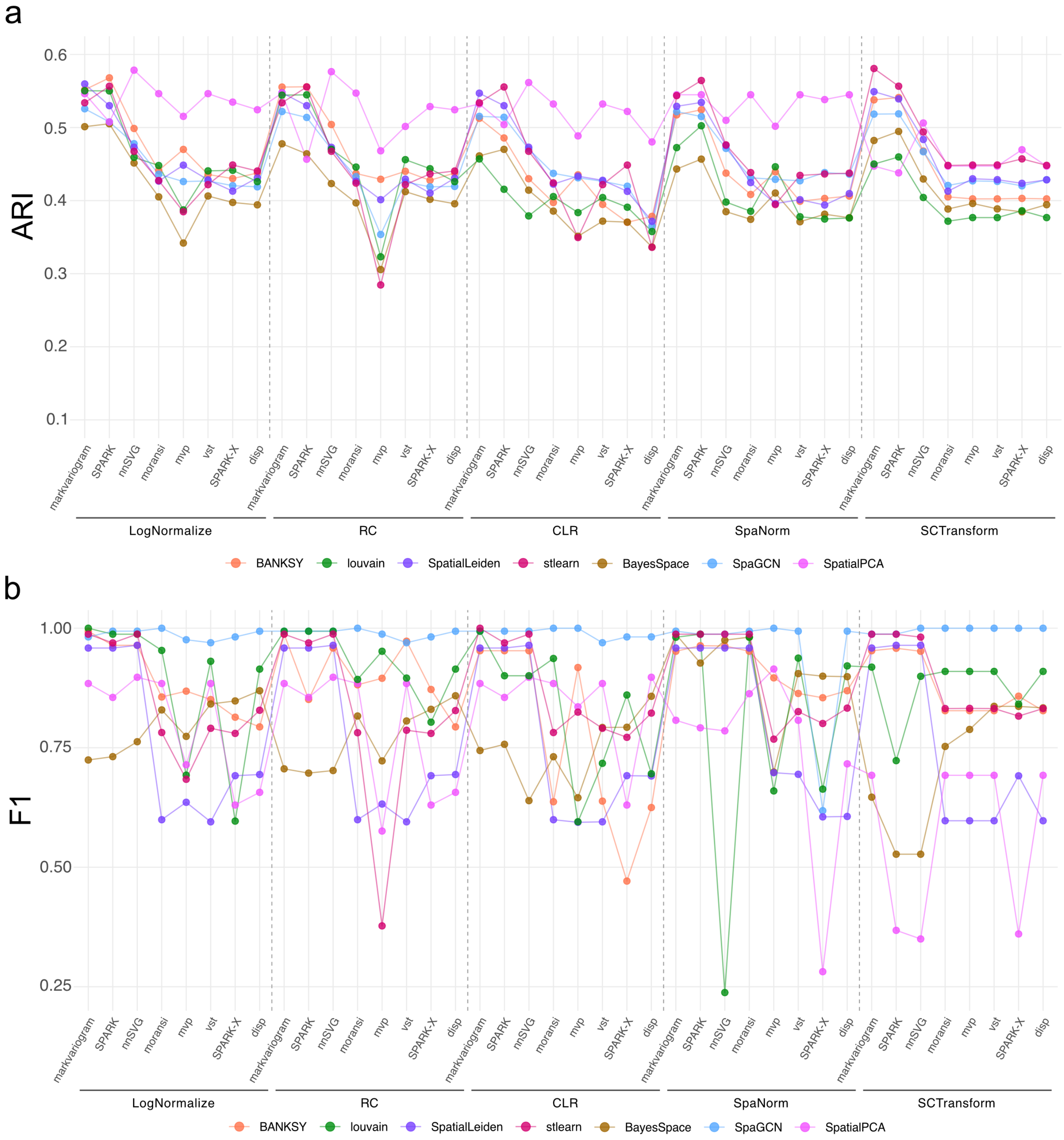


**Supplementary Fig.** 3: **Workflow accuracy performance across samples after hyperparameter optimization a.** Ranking plot showing average ARI over 14 samples based on 280 distinct sST workflows, colored by clustering methods; x-axis labels denote normalization and feature selection combinations. **b.** Ranking plot showing average F1 over 3 samples based on 280 distinct sST workflows, colored by clustering methods; x-axis labels denote normalization and feature selection combinations.

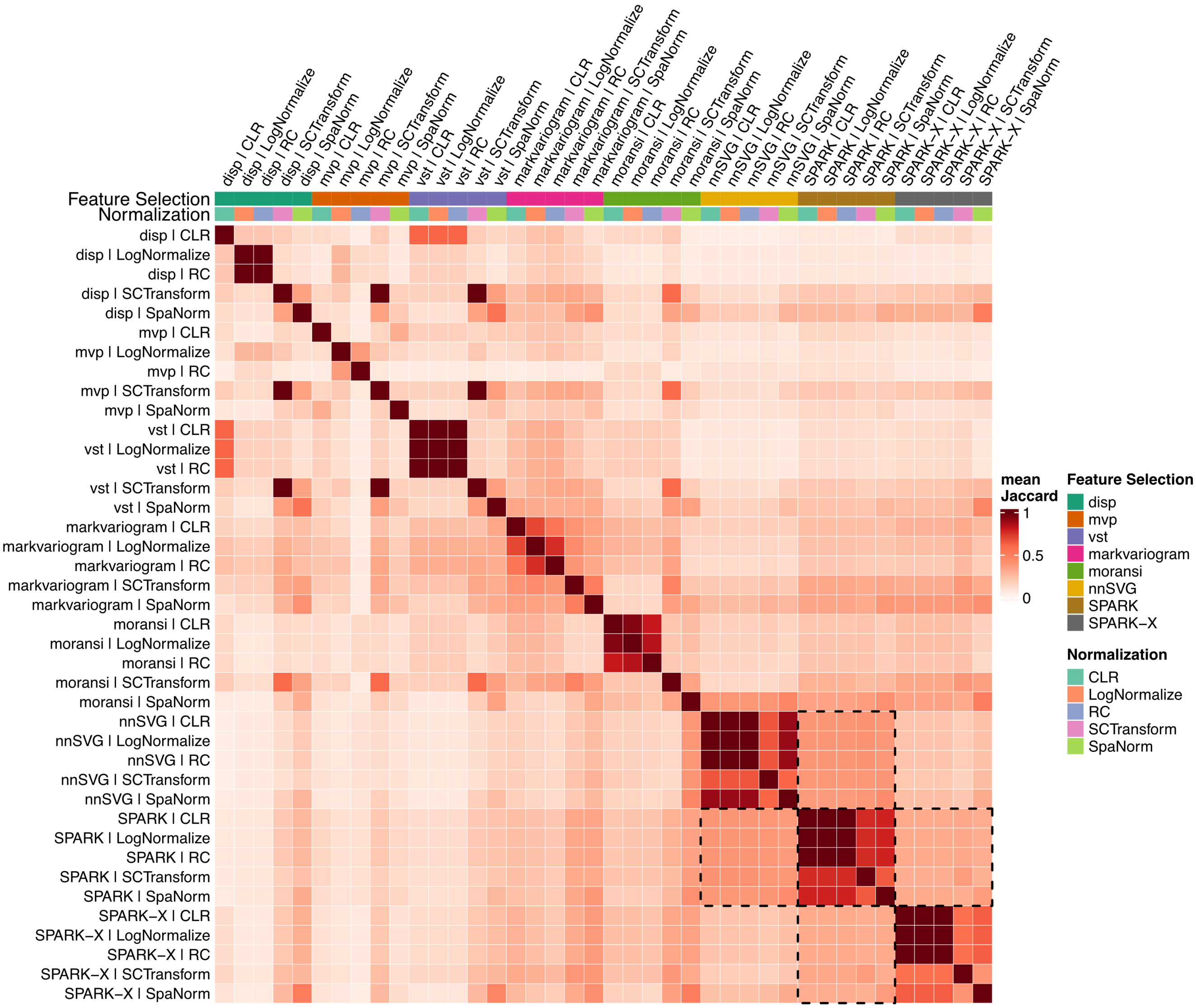


**Supplementary Fig.** 4: **Concordance in feature selection results with different normalization combinations** Heatmap showing mean Jaccard index between different feature selection and normalization method combinations for top 2,000 selected genes. Higher Jaccard index indicates higher concordance.

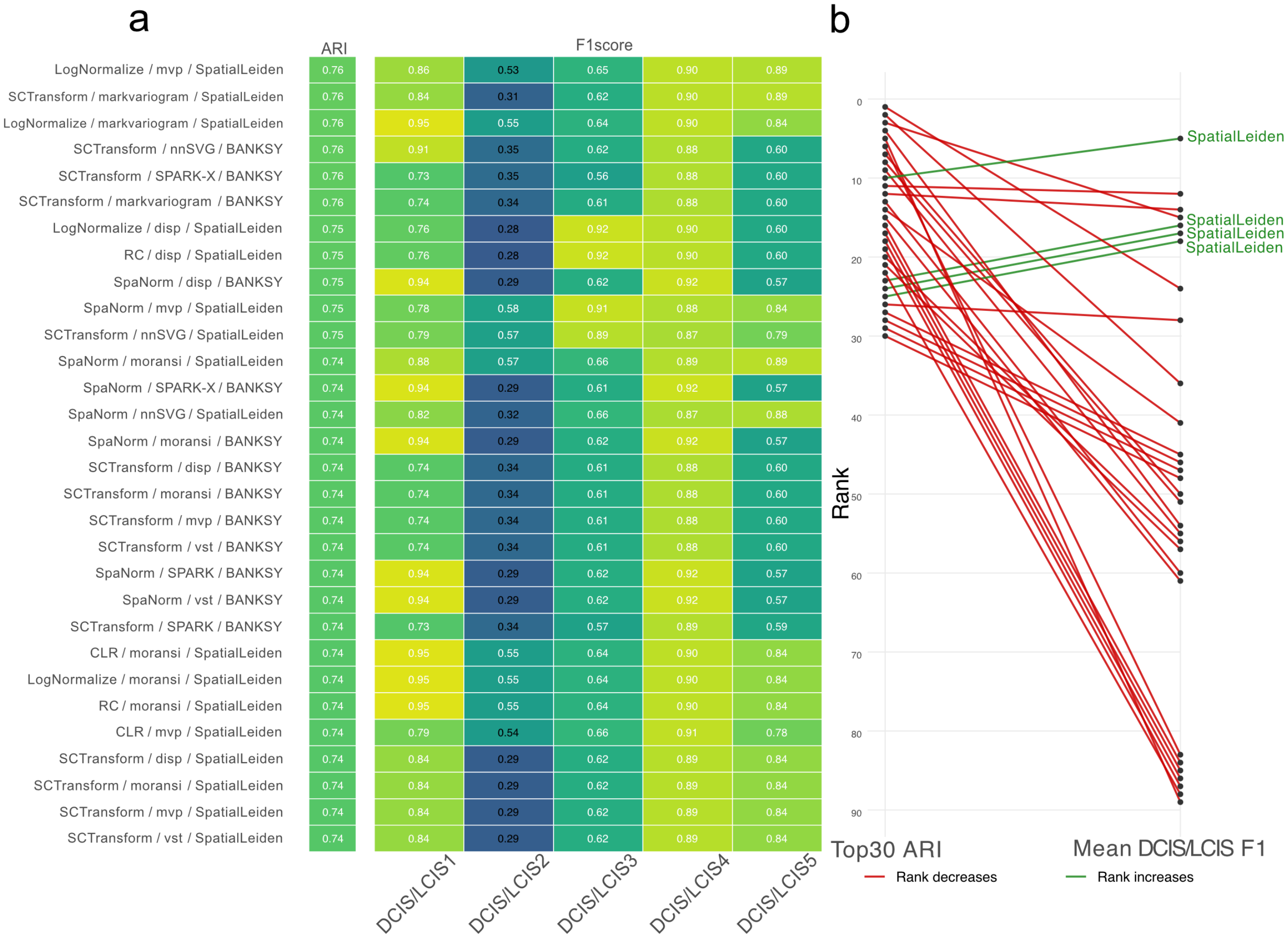


**Supplementary Fig.** 5: **Spatial-domain detection performance of the top 30 ARI-ranked workflows a.** Heatmap plot showing the accuracy performance of top 30 ARI-ranked workflows in detecting five DCIS/LCIS domains. **b.** Ranking plot showing ranking changes in individual workflow between ARI and mean F1 score of five DCIS/LCIS domains.

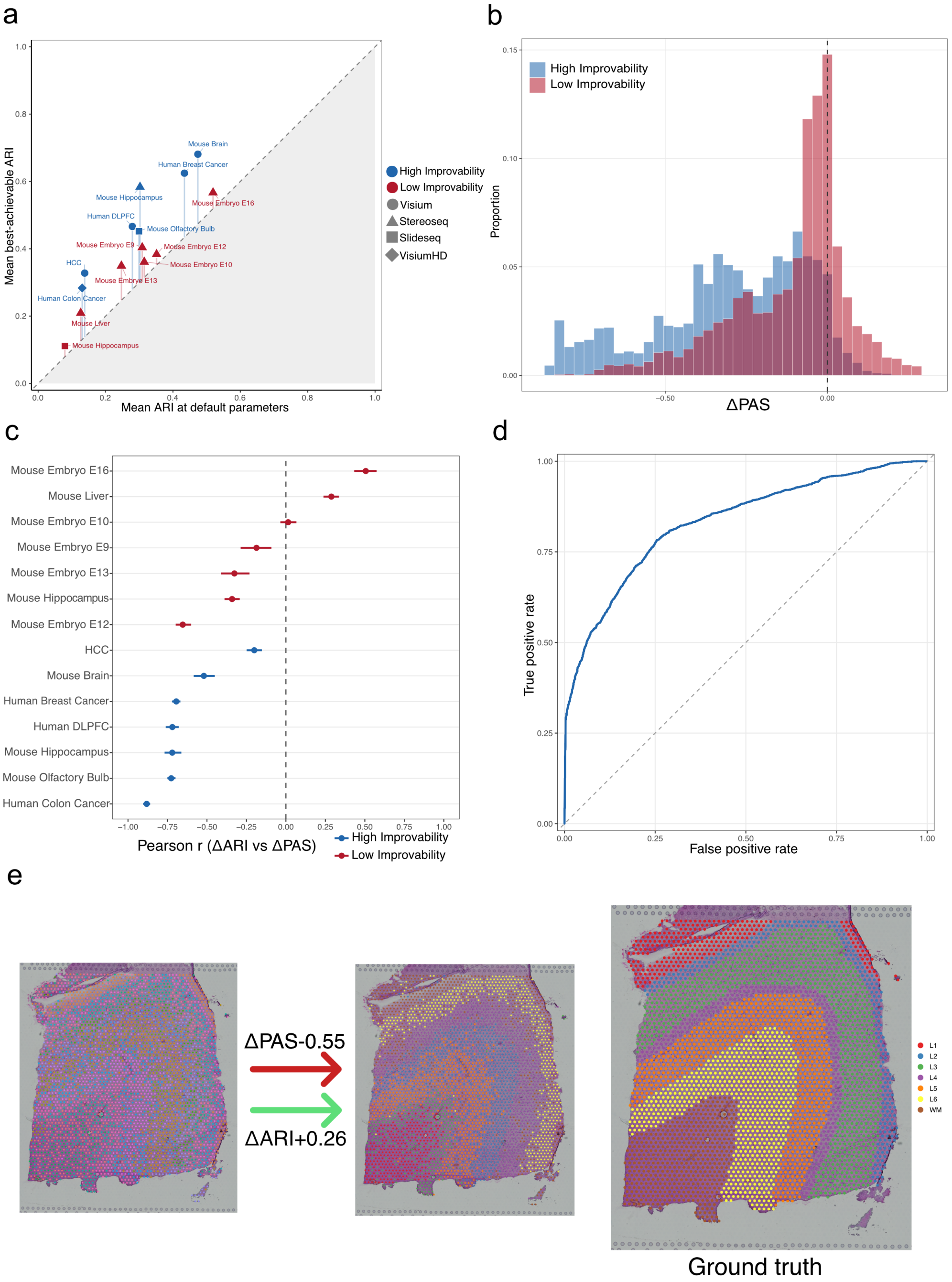


**Supplementary Fig.** 6: **$\Delta$PAS as a promising Ground truth label-free indicator for the improvement of workflow accuracy a.** Scatter plot showing the improvability grouping, mean ARI before and after refinement of each sample. Platform information is denoted by different shape. **b.** Distribution plot showing the proportion of $\Delta$PAS across all parameter trials and all samples, compared between the high- and low-improvability groups (same as in Supple. Fig. 6a). The dashed vertical line denotes no change ($\Delta = 0$). **c.** Forest plot showing the per-sample Pearson correlation between $\Delta$ARI and $\Delta$PAS. One row per sample, each dot indicates within-sample Pearson correlation between $\Delta$ARI and $\Delta$PAS across all parameter trainsl and the horizontal bar indicates 95% bootstrap CI (2,000 resamples with replacement, within sample). Rows coloured by improvability group. Dashed vertical line denotes r = 0. **d.** ROC curve showing $\Delta$PAS as a classifier of $\Delta$ARI. The y-axis shows sensitivity (true positive rate) and the x-axis shows false positive rate. The area under the curve (AUC) was 0.83 (95% CI 0.82–0.84). The diagonal dashed line indicates performance expected by chance (AUC = 0.50). **e.** Change of PAS and ARI in the case of Human DLPFC sample with ground truth labeling.

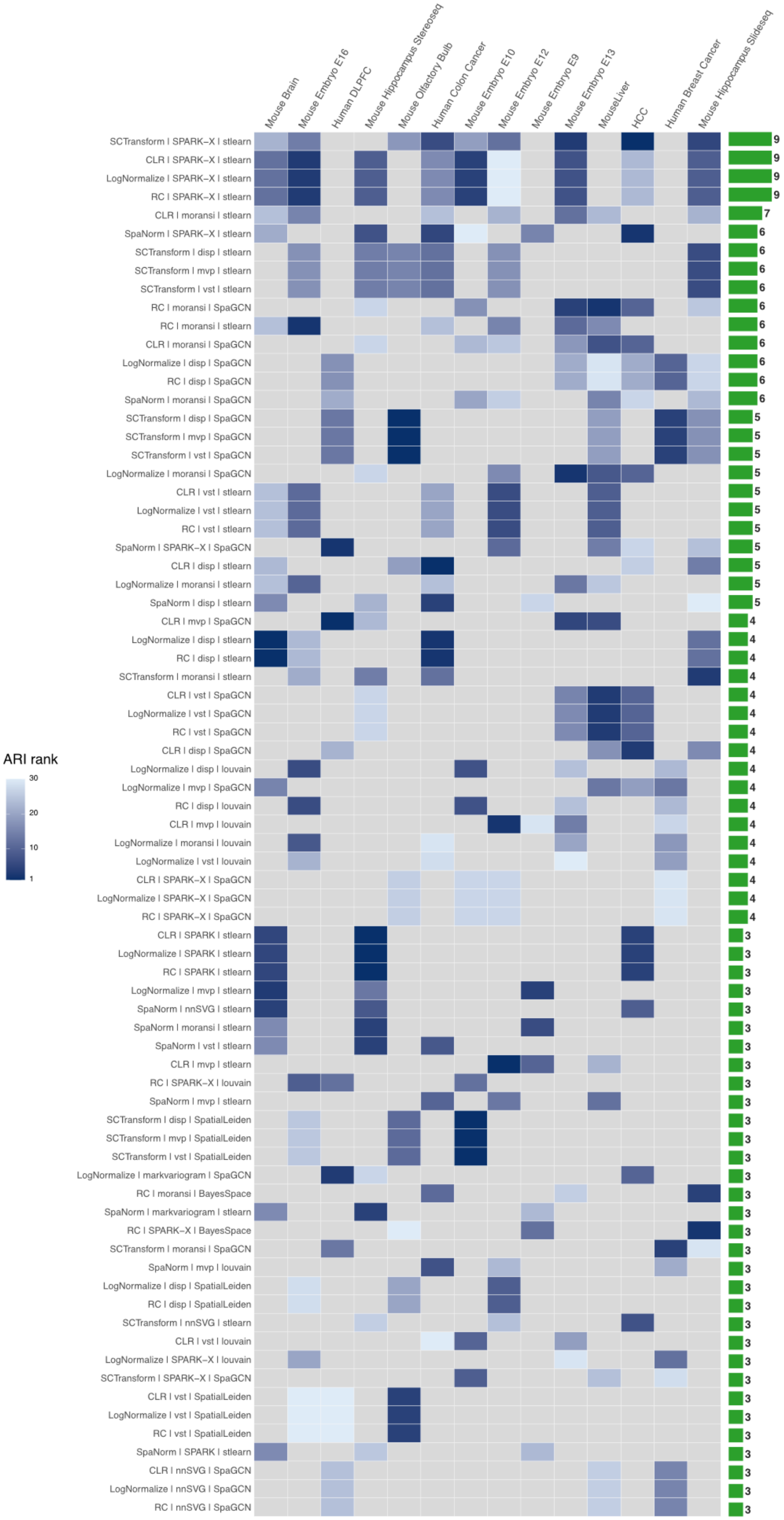


**Supplementary Fig.** 7: **Workflow recurrence across samples' top 30 under default parameter setting** Heatmap showing workflows ranked by ARI within each of 14 samples; rows present workflows appearing in more than three samples' top-30, sorted by recurrence (most universal on top). Cell shading corresponds to the ARI rank within that sample (darker color presents higher ranking, grey color presents ranking outside top-30). The green bar shows each workflow's total recurrence count out of 14 samples.

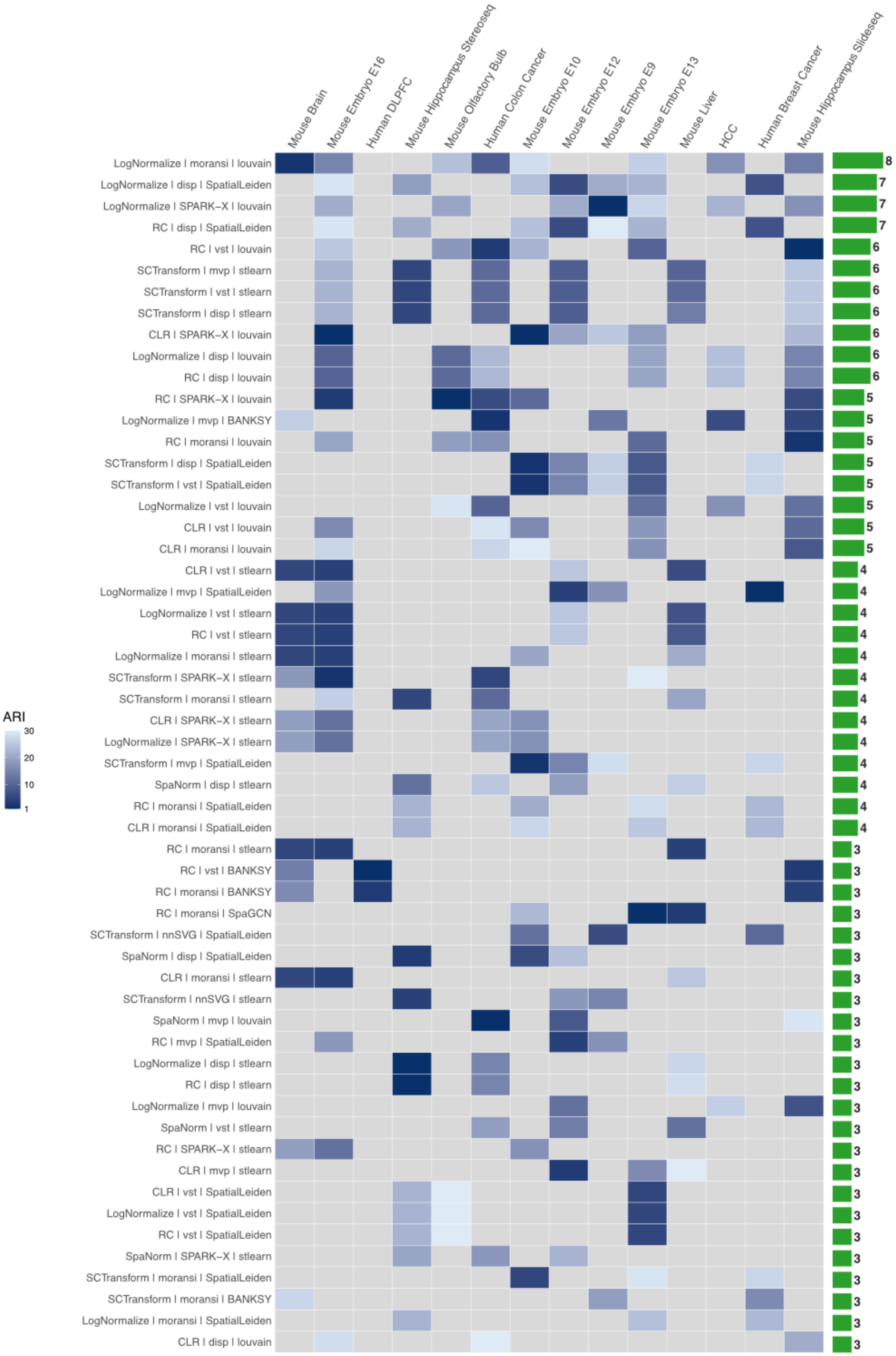


**Supplementary Fig.** 8: **Workflow recurrence across samples' top 30 after hyperparameter optimization** Heatmap showing workflows ranked by ARI within each of 14 samples; rows present workflows appearing in more than three samples' top-30, sorted by recurrence (most universal on top). Cell shading corresponds to the ARI rank within that sample (darker color presents higher ranking, grey color presents ranking outside top-30). The green bar shows each workflow's total recurrence count out of 14 samples.

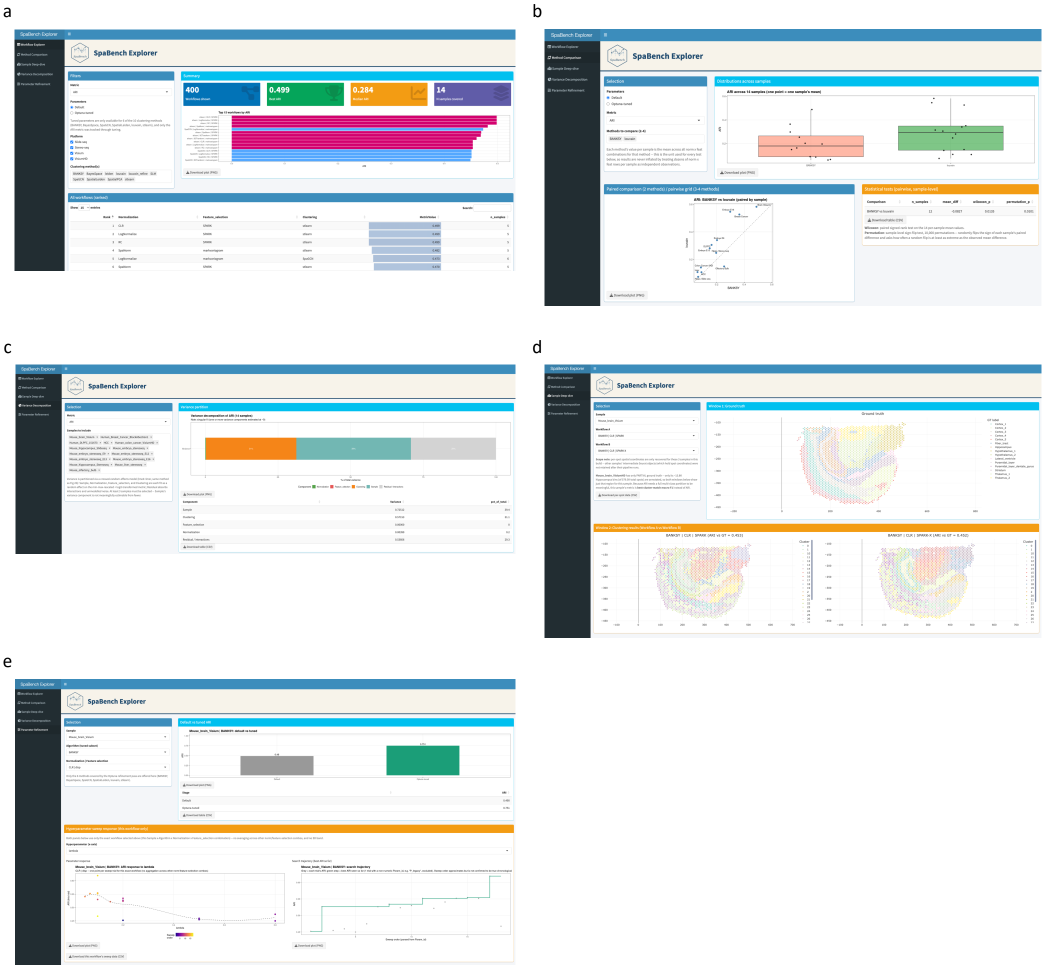


**Supplementary Fig.** 9: **Overview of the SpaBench-Explorer Interface** **a.** Workflow explorer of any workflow performance for any user selected sample or platform. **b.** Method comparison between 2 to 4 clustering algorithms selected by user, either default or after refinement. **c.** Variance decomposition analysis towards user selected metrics and samples. **d.** Sample Deep-dive for 3 mouse brain hippocampus across Visium, Slide-seq, and Visium HD platforms with personalized workflow choices. **e.** Hyperparameter optimization performance of any workflow towards user selected sample.
